# High-fidelity single-molecule DNA mapping via TdT-mediated branch labeling

**DOI:** 10.64898/2026.12.21.775694

**Authors:** Taesoo Kim, Taebin Yun, Gyuri Park, Jaeyoung Bae, Chanyoung Noh, Yejin Kim, Joohee Choe, Priyannth R. Sundharbaabu, Youmin Shim, Sun Dongbang, Sang-Hee Shim, Kwang-il Lim, Jung Heon Lee, Kyubong Jo

## Abstract

Single-molecule DNA mapping reveals the order and spacing of sequence landmarks, but some sites go undetected and closely spaced labels can appear as a single signal. Here we present a signal-amplifying labeling strategy in which terminal deoxynucleotidyl transferase (TdT) extends single-stranded DNA branches, typically 700–800 nucleotides long, from sequence-specific nicks. Scanning electron microscopy (SEM) visualized these branches and resolved two labels just 44 nm (134 bp) apart. In fluorescence images, branch labels produced signals 4.4-fold higher than those of conventional nick-translation labels. Across four optically resolvable sites on λ DNA, fluorescence imaging detected 98.4% of sites with branch labeling, compared with 91.4% with nick translation. Using the diploid HG002 reference genome, 48 of 53 molecules imaged by SEM (91%) met the alignment confidence criteria. In dual-channel optical mapping with branch labels and A/T-selective staining, 96.8% of the 3,160 molecules met the same criteria. Individual molecule maps also revealed candidate structural variants, including translocations and inversions. TdT-generated branches thus provide nanoscale-resolvable, bright landmarks for single-molecule genome mapping.

**Graphical abstract:** 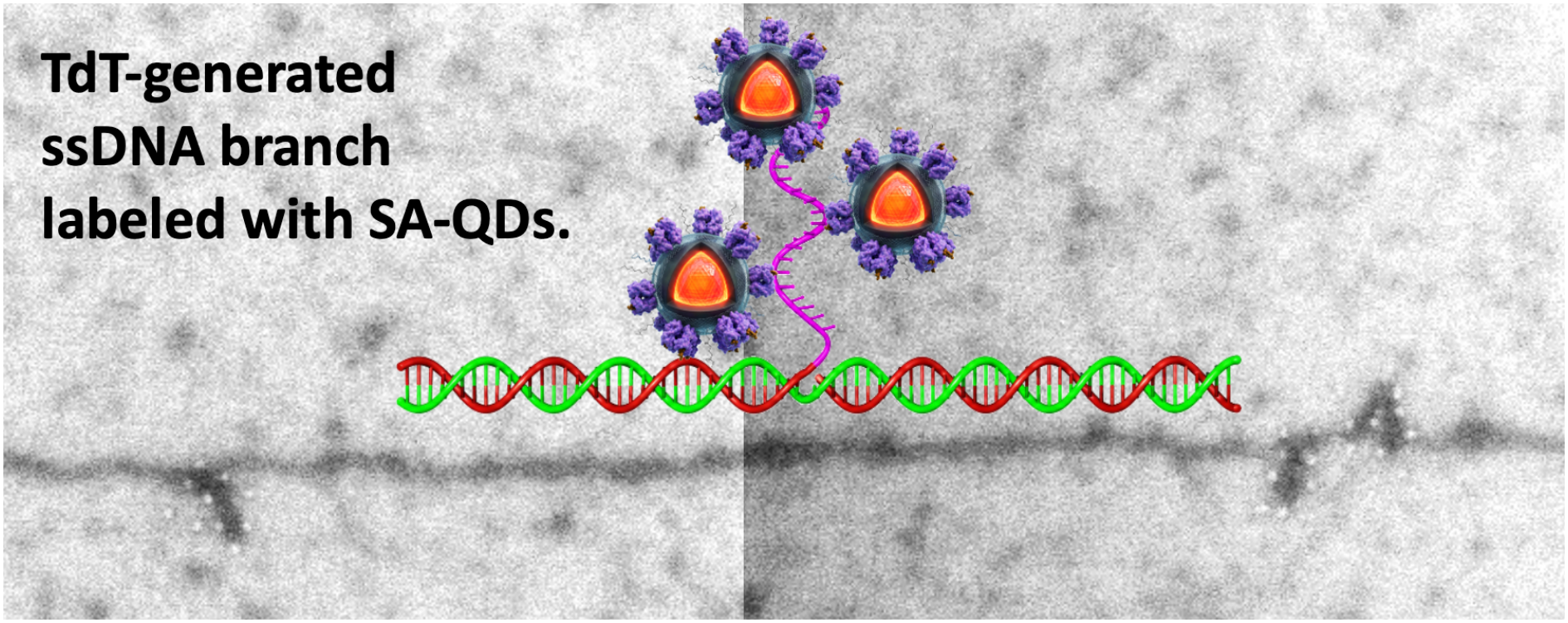

## Introduction

Extracting information directly from individual DNA molecules provides unique insights into complex genome architecture. Optical mapping characterizes these molecules by recording the positions of labeled sequence motifs while preserving long-range genomic continuity [1–5]. Whereas sequencing provides nucleotide-level information, optical mapping reveals long-range genome organization and structural variants that may be difficult to resolve from sequence data alone. Because optical mapping is amplification-free, it avoids PCR-induced bias and preserves native DNA, enabling modification-sensitive analyses when combined with appropriate labeling chemistries [6,7]. Optical mapping has been used to support telomere-to-telomere genome assembly [8–11], structural variation detection [3,12–16], and epigenetic profiling [7,17]. However, single-molecule DNA mapping is susceptible to labeling errors, which are usually corrected by building consensus maps from many overlapping molecules [18,19]. This dependence on molecular coverage limits the analysis of low-input samples and, ultimately, single cells.

DNA labeling strategies differ in how motifs are recognized and how reporters are incorporated. The earliest optical mapping method used restriction digestion to generate fragment maps [1,20]. Later approaches used nick translation to incorporate fluorescent nucleotides at nicking-enzyme sites [2,21], and later strategies introduced methyltransferase-directed conjugation [22–26]. Despite the significant progress, reported site-detection efficiencies range from 70% to 90% [7,26,27]. Sites can go undetected because of incomplete labeling or photobleaching. A second limitation is optical resolution: labels separated by less than the diffraction limit (~600 bp on stretched DNA) merge into a single spot, so even successfully labeled sites may remain unresolved.

Alternatively, dense staining strategies offer a complementary approach by generating continuous fluorescence intensity profiles that reflect local DNA sequence composition [24,28–30]. Such dense staining has recently enabled de novo assembly of the yeast genome [31]. However, analyzing highly complex genomes using dense staining alone remains challenging. To address this limitation, integrating sparse labeling with dense staining has been proposed as a way to improve the efficiency of DNA map interpretation by combining discrete label positions with continuous fluorescence intensity profiles [32]. Building on this concept, we recently introduced dual optical mapping (DOM), which integrates sparse labeling with dense staining [33]. Although DOM improved alignment efficiency, labeling errors still limited the sequence-specific information obtained from individual DNA molecules, leaving some alignments ambiguous.

To achieve reliable target-site detection, we developed a labeling strategy in which sequence-specific nicks serve as initiation sites for terminal deoxynucleotidyl transferase (TdT)-mediated synthesis of localized single-stranded DNA branches [34–36]. These branches, typically 700– 800 nucleotides long, form nanoscale DNA structures that can be imaged directly by SEM [37,38]. Incorporation of multiple biotin-dUTP molecules into each branch enables the recruitment of streptavidin-conjugated quantum dots (SA-QDs) [39] or fluorescent proteins (SA-FPs) [40,41], thereby amplifying the signal at each target site. TdT-branch labeling achieved a site-detection efficiency of 98.4% on λ DNA. We further evaluated this strategy using genomic DNA from HG002 cells, for which a diploid reference genome is publicly available [42]. Of the 53 DNA molecules imaged by SEM, 48 (91%) met the confidence criteria for alignment to this reference. For fluorescence-based mapping, we combined TdT-branch labeling with A/T-selective staining. With hDOM, 96.8% of the 3,160 molecules met the alignment criteria. With RefAligner, the pass rate was 95.3% for the same molecules, compared with 86.3% for Nt.BspQI–Taq polymerase and 79.7% for DLE-1 in two public Bionano datasets [43,44]. Individual molecule maps also revealed patterns suggestive of structural variants, including a localized inversion and a translocation. These results demonstrate that TdT-branch labeling enables SEM-based resolution of closely spaced target sites and provides bright fluorescent landmarks with high target-site detection efficiency for single-molecule mapping.

## Materials and Methods

### TdT-mediated branch labeling

#### Blocking of pre-existing nicks and 3′ termini

Five 2 µL DNA agarose plugs (total volume, 10 µL) were pre-equilibrated in Pol I buffer (10 mM Tris-HCl pH 7.9, 50 mM NaCl, 10 mM MgCl_2_, 1 mM DTT, Enzynomics), were added with an additional 10 µL reaction mixture containing ddNTP mix (1 mM; 1 µL), DNA Polymerase I (10 units; 0.5 µL) in Pol I buffer, resulting in a final reaction volume of 20 µL. Polymerase reactions were carried out at 37 °C for 1 h. The plugs were then washed four times in 1×TE for 5 min, followed by three washes in 1×TE for 20 min each to remove ddNTPs and DNA Polymerase I. Finally, the agarose plugs were equilibrated in NEBuffer 3.1 (100 mM NaCl, 50 mM Tris-HCl, 10 mM MgCl_2_, 100 µg/ml recombinant albumin pH 7.9, NEB) for the nicking enzyme reaction.

#### Nicking

Site-specific nicks were introduced with Nb.BssSI in a 20 μL reaction composed of DNA agarose plug (5 × 2 μL, pre-equilibrated in NEBuffer 3.1), and Nb.BssSI (10 units; 0.5 μL) in NEBuffer 3.1. Incubations were performed at 37°C for 80 min. The agarose plugs were washed in 1×TE four times for 20 min each to remove Nb.BssSI, and then equilibrated for 5 min in 1×TdT buffer.

#### TdT-branch formation

Five DNA agarose plugs equilibrated in 1×TdT buffer (50 mM potassium acetate, 20 mM Tris–acetate; 10 mM magnesium acetate, pH 7.9, Enzynomics) were added with 28 μL mixture containing, 10×TdT buffer (3 μL), 10×CoCl_2_ (2.5 mM, 4 μL), TdT (20 U/µL, 0.5 μL), and DI water (20.5 μL), and incubated at room temperature for 20 min. Subsequently, biotin-dUTP (1 mM; 1 μL) and dCTP (1 mM; 1 μL) were added to the 38 μL reaction (final volume 40 μL), and agarose plugs were incubated at 37 °C for 3 h. After the reaction, 16 units of proteinase K were treated in 200 μL 0.5 M EDTA, 10 mM Tris buffer (pH 8.0) at 37 °C for 1 h. Agarose plugs were washed in 1×TE four times for 20 min each and stored at 4 °C.

#### Digestion of agarose plug for imaging

After TdT reaction, DNA plugs were added with one equivalent volume of 1×TE and melted at 65 °C for 10 min and cooled down to 42 °C for 5 min in water bath. Then, 0.2 units of β-agarase were added per each 2 μL plug and incubated at 42 °C for 1 h. The reaction was finished by inactivating β-agarase at 65 °C for 20 min.

### SEM genome mapping (SGM)

#### Labeling

A 1 µL of DNA solution (diluted to 1 ng/µL) was mixed with streptavidin conjugated quantum dots (SA-QD, 100 nM, 0.3 µL) at room temperature for 10 min. After SA-QD labeling, the DNA solution was added with 1×TE to a final volume of 20 µL and incubated on a prepared membrane at room temperature for 30 min to remove excess SA-QDs. This dialysis membrane (0.025 μm mixed cellulose ester membrane from Merck) was prepared by pre-equilibrating with 25 µL 1×TE at room temperature for 10 min. Finally, the DNA solution was carefully retrieved.

#### SEM Imaging

SEM DNA imaging was performed as described in our previous protocol [45]. Briefly, DNA solution was loaded to a microfluidic device (2.1 µm microchannel height) to deposit DNA molecules onto positively charged silicon wafer. 5 min after DNA loading, 0.5 µL of heavy-metal reagent (UranyLess) was added and incubated for 5 min, followed by the addition of 0.5 µL 0.5% poly(vinylpyrrolidone) (PVP, 40 kDa) solution. After 30 min, the PDMS microfluidic device was carefully detached from the silicon wafer. DNA on the wafer was imaged by SEM (Thermo Fisher Apreo 2S HiVac).

#### Image analysis and mapping

Multiple images were acquired and stitched to fully reconstruct the images of each DNA molecule. The negatively stained dark paths of DNA molecules were traced to measure the length between the QD-labeled branches. The length information of each molecule was converted to maps file. Maps files were aligned by RefAligner [46]. The reference HG002 sequence was HG002 v1.2 (https://github.com/marbl/hg002) [42]. The SGM analysis program is available on GitHub (https://github.com/jolaboffice/TdT). Further details are provided in the Supplementary Methods.

### Human dual optical mapping (hDOM)

#### Fluorescence microscopy imaging

TdT branch-labeled DNA solutions were diluted to 1 ng/μL concentration and stained using one equivalent volume of 500 nM SYTOX Deep Red for 5 min, followed by site-specific staining for 5 min by adding one equivalent volume of 50 nM SA-EGFP (*see* Supplementary Methods). The DNA solution was then diluted to 10 pg/μL concentration and loaded into a microfluidic device (100 µm × 2.1 µm) for visualization under a fluorescence microscope as described in the previous study [47,48].

#### Image analysis and mapping

The hDOM analysis program is uploaded at GitHub (https://github.com/jolaboffice/TdT). Further details are provided in the Supplementary Methods.

## Results

### TdT-mediated DNA branching

TdT-branch labeling was initiated with sequence-specific nicking at defined recognition sites (e.g., Nb.BssSI: C^TCGTG), and TdT then extended the exposed 3′-OH termini to generate protruding single-stranded DNA (ssDNA) branches (Figure 1A). Biotin-dUTP incorporated along each branch created a localized platform for the multivalent binding of streptavidin-conjugated probes. TdT extension generated a discrete branch at each nicking site as shown in the SEM image. DNA backbone and branches were visualized by SEM using a previously described polymer-assisted heavy-metal staining protocol [45]. SA-QDs appeared as electron-dense bright puncta clustered around the protruding ssDNA branch in the SEM image.

**Figure 1.**
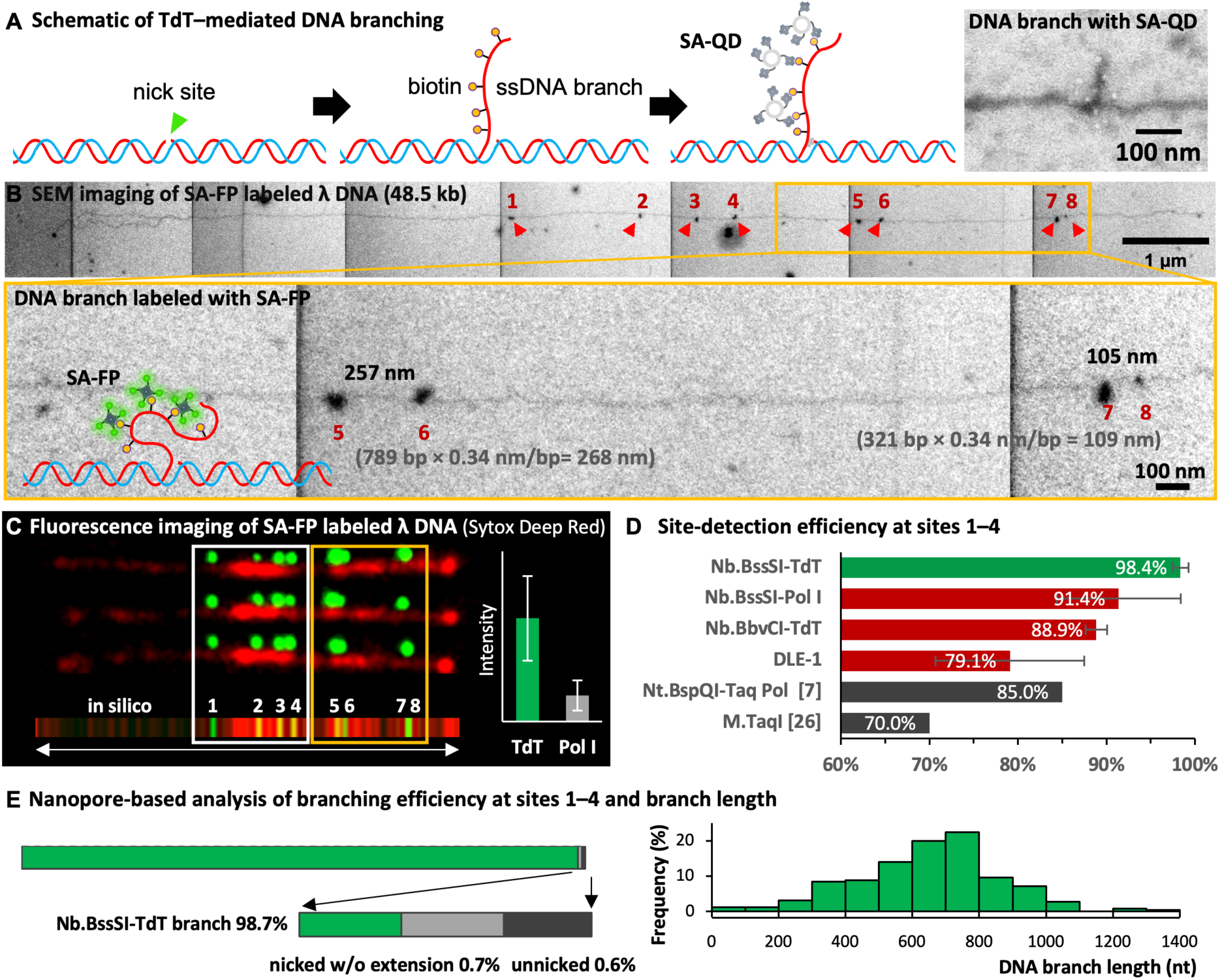
TdT-mediated branch labeling. **(A) Schematic**: TdT extends an ssDNA branch from a nick by adding biotin-dUTP and dCTP. The SEM image shows a branched site bearing multiple SA-QDs, with the DNA backbone visualized by heavy-metal and polymer staining [38]. **(B) SEM image**: TdT-branch-labeled λ DNA. Red arrowheads indicate the eight labeled Nb.BssSI sites (C^TCGTG). The cartoon shows a streptavidin-conjugated fluorescent protein (SA-FP) bound to a branched site. Magnified images resolve closely spaced site pairs 5–6 and 7–8, separated by 789 and 321 bp, respectively, with corresponding measured distances of 257 and 105 nm. **(C) Fluorescence image**: Biotinylated branches are visualized with SA-EGFP (green), while SYTOX Deep Red provides the A/T-specific staining profile (red). Site pairs 5–6 and 7–8 appear as merged puncta. **(D) Site-detection efficiency**. 98.4% for Nb.BssSI–TdT (3,256 sites from 814 molecules), 91.4% for Nb.BssSI–DNA polymerase I (360 sites), 88.9% for Nb.BbvCI–TdT (125 sites), and 79.1% for DLE-1 (339 sites). Error bars represent the standard deviation across labeled sites. From the references, 85% for Nt.BspQI–Taq polymerase [7] and 70% for methyltransferase (M.TaqI) [26]. **(E) Nanopore-based analysis**: Nb.BssSI–TdT branching efficiency was 98.7 ± 0.9% (mean ± SD across sites 1–4), based on 285 nanopore reads. The remaining sites were nicked without extension (0.7%) or unnicked (0.6%). TdT extension lengths show a distribution peaking at 700–800 nucleotides.

DNA branches could also be labeled with streptavidin-conjugated fluorescent proteins (SA-FPs) [40,41]. SA-FP-decorated ssDNA branches appeared as dense clusters of dark puncta in the SEM images (Figure 1B), and the magnified images outlined in the yellow box resolved closely spaced sites that could not be distinguished by fluorescence microscopy as shown in Figure 1C (site pairs 5-6 and 7-8). The inter-label distances measured along the DNA contour were 257 and 105 nm, each approximately 96% of the expected genomic separations of 268 nm (789 bp × 0.34 nm/bp) and 109 nm (321 bp × 0.34 nm/bp), respectively [49].

In fluorescence imaging (Figure 1C), binding of multiple SA-FPs to each branch amplified the signal locally, producing bright labels that could be sensitively detected. TdT-branch labels were 4.4-fold brighter than labels generated by DNA polymerase nick translation and showed lower intensity variability (the inset graph of Figure 1C and Supplementary Figure S1). These bright, discrete fluorescence signals enabled reliable detection of labels at individual sites. Across the four optically resolvable Nb.BssSI sites (sites 1–4), our approach achieved a site-detection efficiency of 98.4% from 3,256 sites of 814 λ DNA molecules (Figure 1D). We then benchmarked TdT-branch labeling against widely used labeling strategies, obtaining site-detection efficiencies of 91.4% for Nb.BssSI–DNA polymerase I nick translation from 360 sites [40], and 79.1% for direct labeling enzyme 1 (DLE-1) from 339 sites [33]. Using the alternative nickase Nb.BbvCI with TdT yielded a site-detection efficiency of 88.9% from 125 sites, lower than that obtained with Nb.BssSI–TdT. Figure 1D also compares previously reported efficiencies of 85% for Nt.BspQI–Taq polymerase nick translation [7] and 70% for M.TaqI methyltransferase labeling for T7 DNA [26]. In this study, we stained DNA using SYTOX Deep Red for A/T-dependent profiles [50], which was consistent with other A/T-specific reagents [30,33,51–53]. A/T-selective staining of the DNA backbone provided complementary sequence information through dual-channel imaging, useful for the analysis of complex human genomic DNA, as discussed in a later section.

To assess Nb.BssSI–TdT labeling efficiency independently of fluorescence measurements, we used Oxford Nanopore sequencing to analyze individual DNA molecules and quantify reaction efficiency at each target site [54]. As shown in Figure 1E, analysis of sites 1–4 across 285 nanopore reads yielded a site-level branching efficiency of 98.7%, consistent with the 98.4% site-detection efficiency measured by fluorescence imaging. The remaining sites (1.3%) were nicked but showed no TdT extension (0.7%) or remained unnicked (0.6%). Nanopore sequencing also enabled measurement of TdT extension lengths, which extended up to approximately 1,400 nucleotides, with the highest frequency in the 700–800-nucleotide range.

### SEM-based genome mapping of the human genome (HG002)

We next extended TdT-branch labeling to human genomic DNA molecules. Although electron microscopy (EM)-based genome mapping has been explored previously [55–57], including in our recent studies [37,38], these efforts were limited to relatively small substrates such as λ DNA (48.5 kbp). Extending this approach to human genomes has been challenging because complete genome sequences are unavailable for most cell lines. The recent release of HG002 sequence (v1.2, https://github.com/marbl/hg002) provides a reference for benchmarking genome-mapping performance [42]. Thus, we performed SEM-based genome mapping using DNA from the HG002 cell line (GM24385, Coriell). Nb.BssSI recognition sites (C^TCGTG) occurred at an average density of 13.47 sites per 100 kbp (Supplementary Figure S2).

Figure 2A shows a 132.2-kbp DNA molecule imaged by SEM at 50,000× magnification; the image stitched from 13 fields of view contains 23 labeling sites. The two labels, one at each end, were excluded from the analysis. The red and blue magnified regions reveal branched DNA structures, in which multiple SA-QDs mark individual TdT-branch sites. In the blue box, two labeling sites separated by 70 nm are clearly resolved as two distinct features. We constructed an SEM-based genome map and aligned it to the HG002 reference genome using RefAligner [46], which reported a −log_10_P value, a normalized measure of alignment quality. Figure 2A shows the two highest-scoring placements to the maternal and paternal chromosome 19 homologs at 44.985 Mb (chr19_m) and 45.069 Mb (chr19_p), with −log_10_P of 25.8 and 25.8, respectively. The next alignment had a substantially lower −log_10_P (5.7). The large −log_10_P gap between the first two placements and all other candidate loci supports high-confidence assignment of the molecule to this chromosome 19 locus, irrespective of haplotype (SEM-based genome mapping (SGM) analysis report in Supplementary Figure S3).

**Figure 2.**
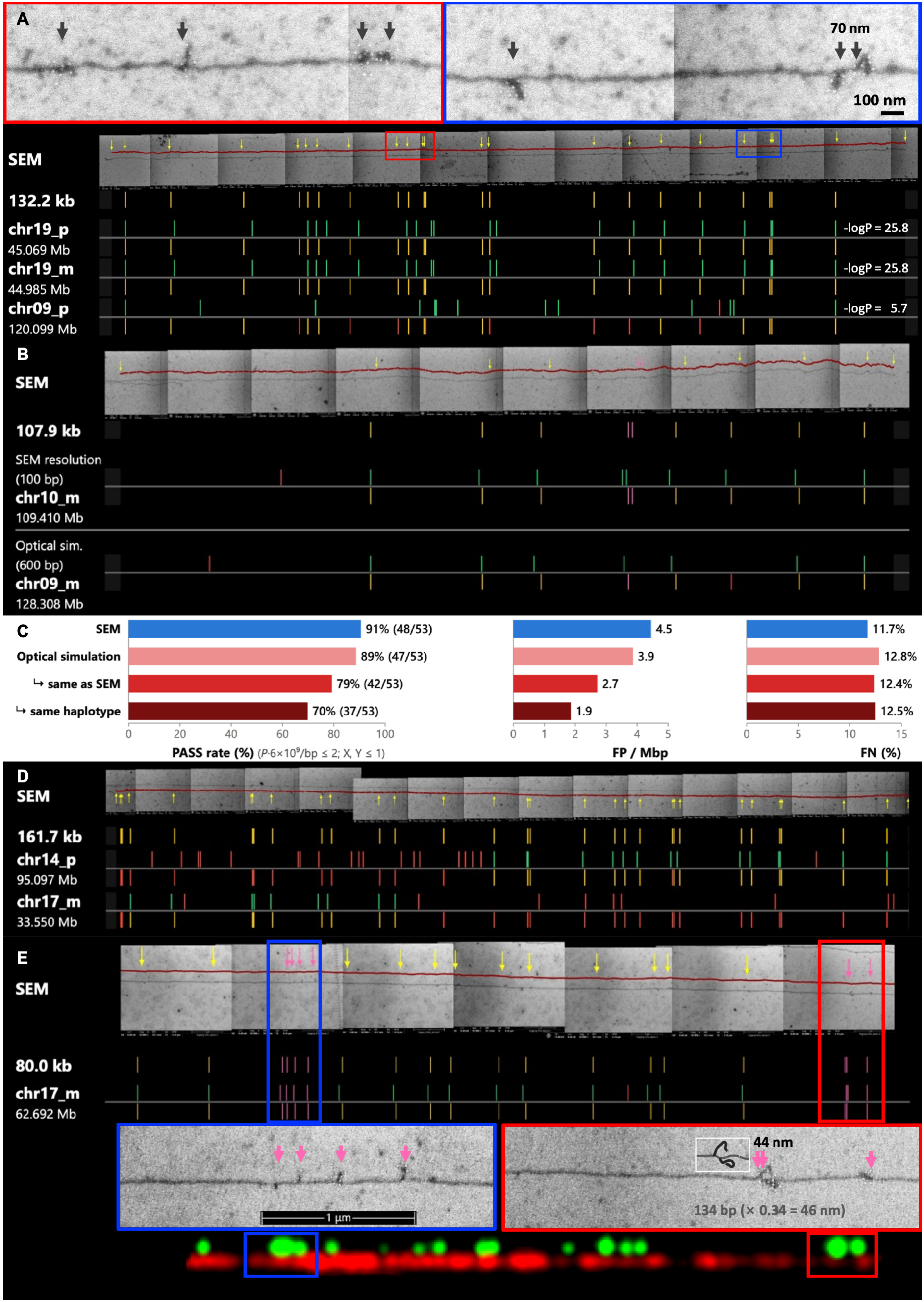
SEM-based genome mapping (SGM) of the HG002 human genome. **(A) Representative SGM image.** Magnified SEM views of TdT-labeled ssDNA branches bearing multiple SA-QDs in the regions outlined in red and blue, and a stitched SEM image of a 132.2-kbp DNA molecule aligned to the HG002 reference genome. Arrows indicate detected labels, and green vertical lines on the simplified strips mark the detected labels and the corresponding reference positions. **(B) SEM vs. optical resolution.** Example of a simulated optical-resolution map (labels separated by ≤600 bp merged) aligned to a different genomic location (chr09_m) than the corresponding SEM-based map (chr10_m). **(C) Statistics.** Alignment pass rates (left), false-positive labels per megabase (FP/Mbp; center), and false-negative labeling rates (FN; right) for 53 DNA molecules longer than 60 kbp with ≥2 labels per 100 kbp. Alignments passed if (P × 6 × 10^9^)/L was ≤2 for autosomes or ≤1 for sex chromosomes, where P is the alignment P-value and L is the molecule length in base pairs. SEM maps passed for 48 of 53 molecules (91%), with 4.5 FP/Mbp and 11.7% FN. Simulated optical-resolution maps passed for 47 of 53 molecules (89%), with 3.9 FP/Mbp and 12.8% FN. Of these 47 maps, 42 aligned to the same locus as the corresponding SEM map (“same as SEM”; 79% of all 53 molecules), with 2.7 FP/Mbp and 12.4% FN. Of these 42 maps, 37 also matched the haplotype assigned by SEM (dark red bars, “same haplotype”; 70% of all 53 molecules), with 1.9 FP/Mbp and 12.5% FN. **(D) Putative translocation.** The right segment aligns well to chr14_p, whereas the left segment aligns well to chr17_m, with an unaligned region between them. **(E) The same genomic region by SEM and fluorescence image.** Comparison of acquired SEM-based map and fluorescence images from the same genomic region. Red and blue boxes highlight closely spaced labels resolved by SEM but merged in the optical fluorescence images.

Figure 2B illustrates how the higher spatial resolution of SGM can prevent erroneous genome mapping. To simulate optical resolution, we generated label patterns from the same molecules by merging labels separated by 600 bp or less. EM-resolution SGM mapped the molecule to chromosome 10 (chr10_m, 109.410 Mb). In contrast, simulated optical-resolution mapping assigned the same molecule to chromosome 9 (chr09_m, 128.308 Mb). This discrepancy arose because the labels marked by pink arrows were resolved by SEM but merged into single labels under simulated optical-resolution conditions, which led to an incorrect genomic locus.

To quantify SEM-based genome-mapping performance, we analyzed 53 DNA molecules using RefAligner. For confident alignment, we defined a length-adjusted alignment statistic, S = (P × 6 × 10^9^)/L, where P is the alignment P-value, L is the molecule length in base pairs, and 6 × 10^9^ bp is the diploid genome size. Alignments passed if S was ≤ 2 for autosomes or ≤ 1 for sex chromosomes. RefAligner reports −log_10_(P). For the SEM maps, the corresponding −log_10_(P) cutoff varied with molecule length and ranged from 3.95 to 4.65. As shown in Figure 2C, 48 of 53 molecules (91%) met this criterion, with 4.5 false-positive labels per megabase (FP/Mb) and a false-negative labeling rate (FN) of 11.7%. We visually inspected the alignment results for all 53 DNA molecules (Supplementary Figure S4). A few molecules that did not meet the alignment confidence criteria showed ambiguous patterns suggestive of translocations (Supplementary Figure S5). The molecule shown in Figure 2D met the confidence criterion based on the alignment of its right segment to chr14_p (−log_10_P = 9.3), whereas its left segment remained unaligned. When analyzed separately, the left segment aligned well to chr17_m. This pattern is consistent with a putative translocation, although the event has not been validated using an orthogonal method.

We repeated the analysis using simulated optical-resolution maps generated by merging labels separated by ≤600 bp, as in Figure 2B. Two of the 53 molecules were folded and could not be analyzed at optical resolution (Supplementary Figure S6). Of the remaining 51 maps, 47 met the same criterion used for the SEM maps, but five of these aligned to genomic locations different from those identified by SEM-based mapping. These discrepancies could be explained by limitations in resolution, as illustrated in Figure 2B. Thus, 42 of the original 53 molecules (79%) yielded alignments concordant with the SEM-based results under simulated optical-resolution conditions. FP/Mb was lower than in SEM-based mapping, likely reflecting the reduction in the number of resolved labels caused by merging, whereas FN% was similar between the two methods.

Figure 2E compares SEM and fluorescence images from the same genomic region. In the blue box, four branches within 2.5 kbp (0.86 µm) indicated by pink arrows correspond to an elongated spot (1.3 kbp, 400 nm) and an adjacent spot in the optical-resolution image and in the red box, three branches in the SEM image correspond to two fluorescent spots; two of these branches, separated by 44 nm (134 bp), were resolved by SEM.

These results demonstrate that high-resolution SEM-based genome mapping produced high-confidence alignments for a larger proportion of molecules than optical-resolution mapping. However, the main limitation of SEM-based genome mapping is the time required for image acquisition. Imaging the 132.2-kbp DNA molecule shown in Figure 2A required 13 images, each requiring 8 s of scanning plus additional time for alignment. Although expensive automated SEM imaging equipment could facilitate large-scale data collection, the current workflow limits the number of molecules that can be imaged.

### Human dual optical mapping (hDOM) of HG002

We next used fluorescence imaging of TdT-branched DNA to generate optical maps of the human genome. Although fluorescence imaging has lower spatial resolution than SEM-based genome mapping, it allows much faster image acquisition. For dual optical mapping, we labeled the TdT branches with SA-EGFP and used SYTOX Deep Red for A/T-selective staining.

Figure 3A shows a representative image of a 230-kbp DNA molecule from the HG002 cell. Because surface-deposited DNA molecules often appear slightly curved in our system, each molecule was traced along its contour and digitally straightened to enable accurate length determination and genome alignment. Green diamonds above the straightened image (L 230 kb) mark the positions of green-channel TdT-branch labels detected using a machine-learning-based label recognition method (https://github.com/jolaboffice/TdT).

**Figure 3.**
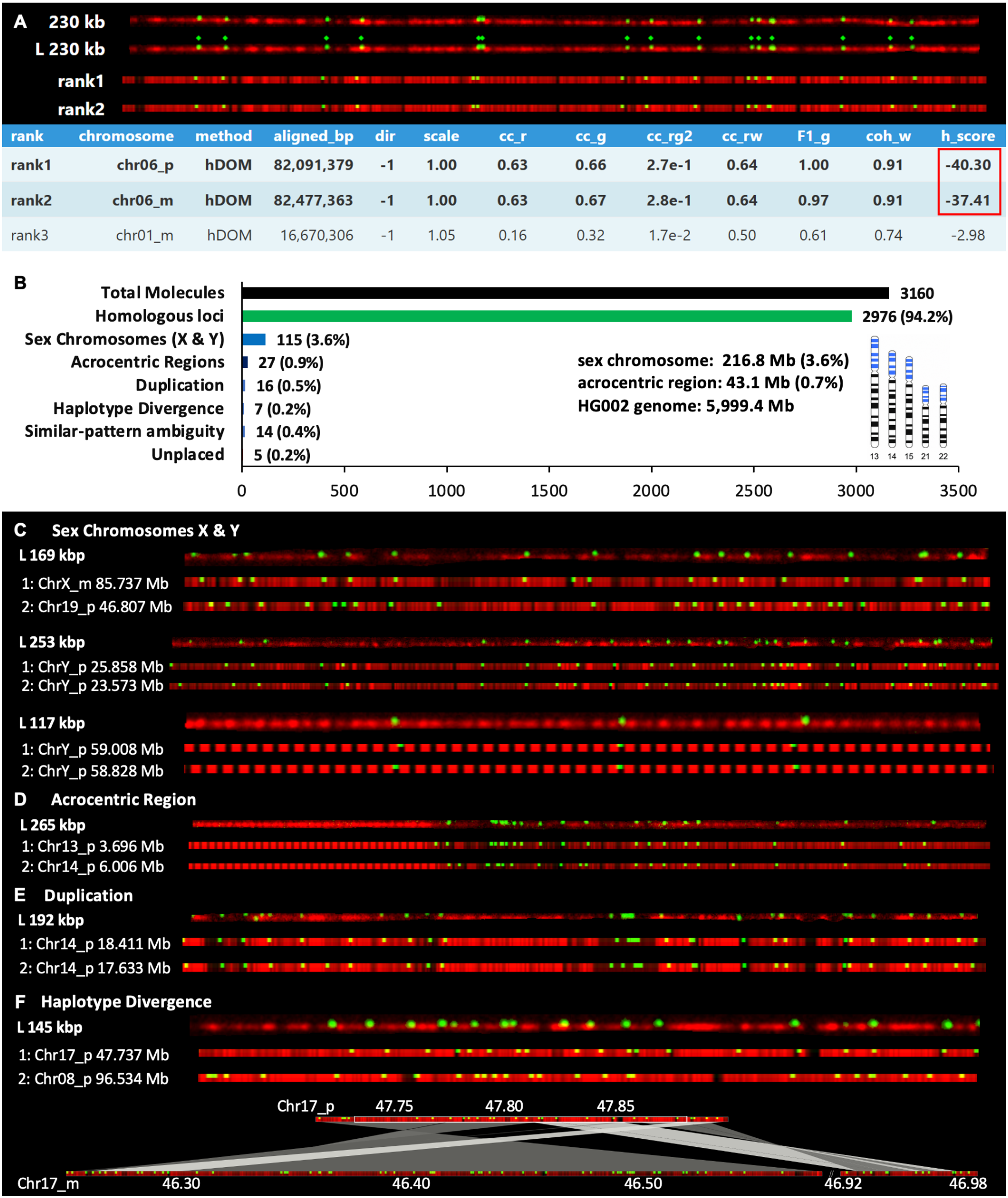
HG002 dual optical maps. (A) Representative example. A 230-kbp hDOM molecule aligned with homologous placements at chr06_p (82.09 Mb) and chr06_m (82.48 Mb). Table abbreviations: cc_r and cc_g, red- and green-profile cross-correlations; cc_rg2 (= cc_r × cc_g^2^), combined correlation metric; cc_rw, local window red-profile correlation; F1_g, green-label F1 score; coh_w, coherence of local window displacements; h_score, log_10_(P). **(B) Classification of 3,160 molecules.** Homologous loci (94.2%), sex chromosomes (3.6%), haplotype-divergent regions (0.2%), acrocentric regions (0.9%), duplication (0.5%), ambiguous assignments due to similar label patterns (0.4%) and unplaced molecules (0.2%). **(C) Sex chromosomes.** A 169-kbp molecule with its top-ranked placement on chrX_m and a second-ranked placement on chr19_p; 253- and 117-kbp molecules with multiple placements on chromosome Y. **(D) Acrocentric regions.** A 265-kbp molecule showing similar label patterns at its two top-ranked placements on chr13_p (3.696 Mb) and chr14_p (6.006 Mb). **(E) Duplication.** A 192-kbp molecule aligned to duplicated regions on chr14_p (18.411 Mb, rank 1; 17.633 Mb, rank 2). **(F) Haplotype divergence:** A 145-kbp molecule aligned to chr17_p, with a second-ranked placement on chr08_p rather than chr17_m owing to substantial differences between the homologous regions. Gray connectors indicate corresponding sequence segments [59,60].

Alignment followed a two-step strategy. Candidate genomic placements were identified through genome-wide profile correlation [33] and a complementary green-label-based search using Maligner [58]. To accommodate local variation in DNA stretching, candidates were then rescored and ranked using a combination of local A/T-profile correlation, green-label agreement, and coherence of window displacements. Placement quality was summarized by h_score with lower values indicating better fit (Methods; Supplementary Figure S7). An example hDOM analysis report is shown in Supplementary Figure S8.

Figure 3A shows a representative molecule from the homologous category. The two highest-ranked matches were the paternal locus at 82.091 Mb on chr06_p (h_score = −40.30) and the maternal locus at 82.477 Mb on chr06_m (h_score = −37.41). These homologous loci had nearly identical label patterns, and both alignments yielded the same red-channel correlation coefficient (cc_r = 0.63). The maternal locus had 16 labels, including an additional label at the rightmost end, whereas the paternal locus had 15. The 15 labels observed on the molecule matched the paternal pattern. All remaining candidates scored substantially worse, with an h_score of −2.98 for the third-ranked candidate. Overall, the two highest-ranked matches corresponded to homologous loci for 94.2% of the 3,160 molecules analyzed (Figure 3B).

Figure 3B also summarizes cases in which homologous-pair assignment was not applicable. Molecules assigned to chromosomes X or Y accounted for 3.6% of the dataset, matching their combined genomic proportion (3.6%). Acrocentric regions, which contain repetitive sequences shared among nonhomologous chromosomes [61,62], accounted for 0.9% of the molecules, compared with their genomic proportion of 0.7%. Other duplicated regions and haplotype-divergent regions accounted for 16 molecules (0.5%) and seven molecules (0.2%), respectively. An additional 14 molecules (0.4%) were classified as ambiguous because similar label patterns produced second-ranked placements at nonhomologous loci without clear evidence of duplication. Representative examples are shown in Figure 3C–F. The remaining five molecules (0.2%) could not be aligned to the reference genome despite individual inspection and expanded searches.

Figure 3C–F illustrates representative cases in which the two highest-ranked placements did not correspond to homologous loci. In Figure 3C, a 169-kbp molecule had its top-ranked placement on chromosome X, with a substantially weaker second-ranked match on chr19_p. In contrast, 253- and 117-kbp molecules produced multiple high-ranking placements within chromosome Y. Such ambiguity is consistent with the repetitive sequence organization of regions such as Yq12 [10,42,63,64], which can limit precise locus assignment. In the acrocentric example, a 265-kbp molecule produced candidate placements across acrocentric chromosomes. The top two placements were on chr13_p and chr14_p (Figure 3D). This example illustrates how shared repetitive patterns can favor nonhomologous placements over the corresponding homologous locus. A similar ranking pattern occurred in duplicated regions: a 192-kbp molecule matched two loci on chr14_p more strongly than their homologous counterpart on chr14_m (Figure 3E). Finally, a 145-kbp molecule had its top-ranked placement on chr17_p and its second-ranked placement on chr08_p rather than chr17_m (Figure 3F). The corresponding maternal region showed substantial structural differences in the HG002 reference assembly, resulting in distinct hDOM patterns between the homologs. This locus lies within 17q21.31, a region known for structural polymorphism [59,60].

### hDOM–RefAligner concordance and comparison with public Bionano datasets

We compared hDOM and RefAligner alignments for the same 3,160 Nb.BssSI–TdT-labeled molecules (Figure 4), applying the same thresholds for S to both methods: S ≤ 2 for autosomes and S ≤ 1 for sex chromosomes. For hDOM, we obtained P from the alignment score as P = 10^h_score^. The pass rates were 96.8% for hDOM and 95.3% for RefAligner (Figure 4A). Of the 2,925 molecules that passed with both methods, 2,521 mapped to the same top-ranked locus (79.8% of all 3,160 molecules). For the remaining 404 molecules, two methods identified different loci. Because hDOM uses A/T-specific staining profiles in addition to TdT-label positions, it may be more likely to identify the correct locus when candidate loci have similar TdT-label patterns. Among the 2,521 molecules mapped to the same locus, the methods also agreed on the haplotype for 1,631 (51.6% of all molecules); they assigned the other 890 to opposite homologs. False-positive label densities were 5.5 labels per megabase (FP/Mbp) for hDOM and 5.1 FP/Mbp for RefAligner. For RefAligner, this density was 4.4 FP/Mbp in both the same-locus and same-haplotype subsets (Figure 4B). False-negative labeling rates were 18.1% for hDOM and 14.8% for RefAligner; the corresponding RefAligner rates were 14.0% for the same-locus subset and 14.3% for the same-haplotype subset (Figure 4C).

**Figure 4.**
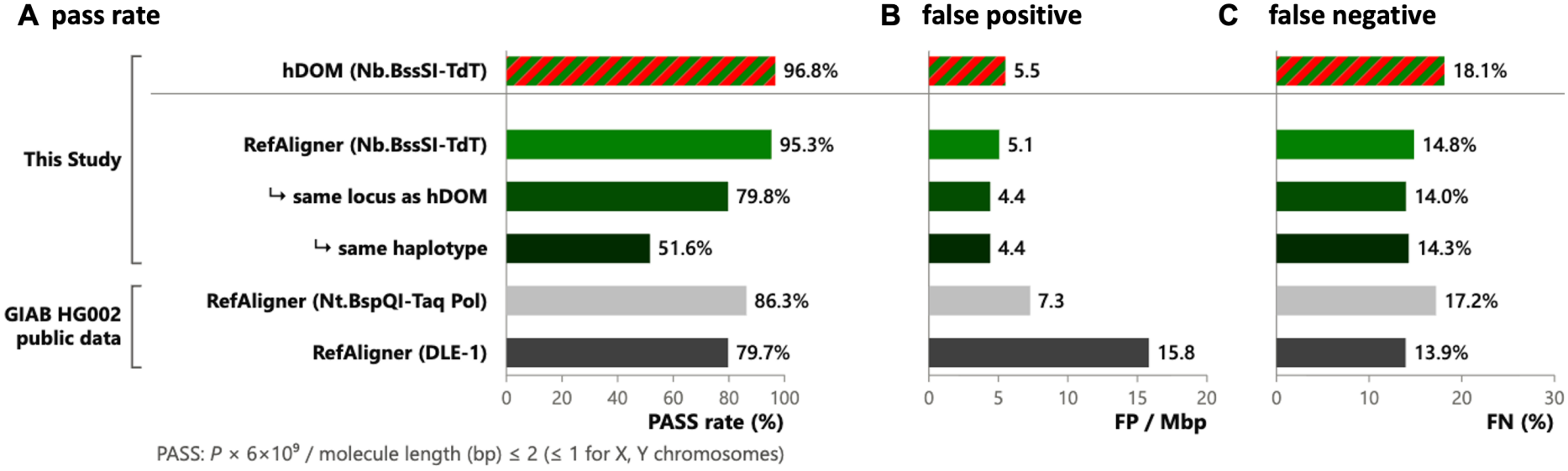
Alignment pass rates and labeling errors across optical mapping datasets. **(A) Alignment pass rate.** Of the 3,160 Nb.BssSI–TdT-labeled molecules, 96.8% passed with hDOM and 95.3% with RefAligner. Both methods assigned 2,521 molecules (79.8% of all molecules) to the same top-ranked locus with passing alignments; of these, 1,631 (51.6% of all molecules) also matched the same haplotype. For the public HG002 datasets, 86.3% of Nt.BspQI–Taq polymerase-labeled molecules and 79.7% of DLE-1-labeled molecules passed with RefAligner. **(B) False-positive labels per megabase (FP/Mbp).** For Nb.BssSI–TdT, hDOM and RefAligner yielded 5.5 and 5.1 FP/Mbp, respectively. Both RefAligner concordance subsets yielded 4.4 FP/Mbp, compared with 7.3 for Nt.BspQI–Taq polymerase and 15.8 for DLE-1. (**C) False-negative labeling rate (FN%).** For Nb.BssSI–TdT, FN was 18.1% with hDOM and 14.8% with RefAligner. The rates were 14.0% for the same-locus subset and 14.3% for the same-haplotype subset, compared with 17.2% for Nt.BspQI–Taq polymerase and 13.9% for DLE-1. Raw files for both public datasets were obtained from Genome in a Bottle (GIAB) [43]. Each dataset comprised 3,160 molecules at least 80 kbp long. RefAligner analyses used the -A 1 option without a minimum label-count filter. An alignment passed if (P × 6 × 10^9^)/L was ≤2 for autosomes or ≤1 for chromosomes X and Y, where P is the alignment P-value and L is the molecule length in base pairs.

We next compared two public GIAB HG002 datasets [43]. To match the hDOM dataset, we randomly sampled 3,160 molecules ≥80 kbp from each GIAB dataset. No minimum label-count filter was applied. In both GIAB datasets, RefAligner alignments were evaluated with the same criteria: (P × 6 × 10^9^)/L ≤ 2 for autosomes and ≤ 1 for sex chromosomes. Across both datasets, the corresponding molecule-specific −log_10_(P) cutoffs ranged from 3.25 to 4.87, with a median of 4.2, close to the default RefAligner cutoff of 4. The pass rate was 86.3% for Nt.BspQI–Taq polymerase and 79.7% for DLE-1 (Figure 4).

False-positive label densities were lower for the Nb.BssSI–TdT molecules (5.5 FP/Mbp with hDOM and 5.1 FP/Mbp with RefAligner) than for either GIAB dataset analyzed with RefAligner (7.3 FP/Mbp for Nt.BspQI–Taq polymerase and 15.8 FP/Mbp for DLE-1). False-negative labeling rates were broadly similar across the four analyses, ranging from 13.9% to 18.1%. Apparent false positives and false negatives may reflect limitations of the labeling methods, stochastic variation in labeling across individual molecules. Mutations that arise during cell culture could also create or disrupt labeling sites, producing apparent differences from the reference map. In the next section, we describe single-molecule mapping patterns consistent with a translocation and an inversion in the HG002 cell line.

### Single-molecule structural variant patterns in HG002

Similar to the SEM-based example in Figure 2D, Figure 5A shows a putative translocation involving chromosomes 4 and 10. The right segment of a 252-kbp molecule aligned well to chr04_m, whereas the left segment did not match this locus. When aligned separately, the left segment matched chr10_m, suggesting a t(4;10) translocation. To investigate this possibility, we performed karyotyping and observed an elongated chromosome 4 and a shortened chromosome 10, consistent with the proposed rearrangement (Figure 5A, right inset; Supplementary Figure S10).

**Figure 5.**
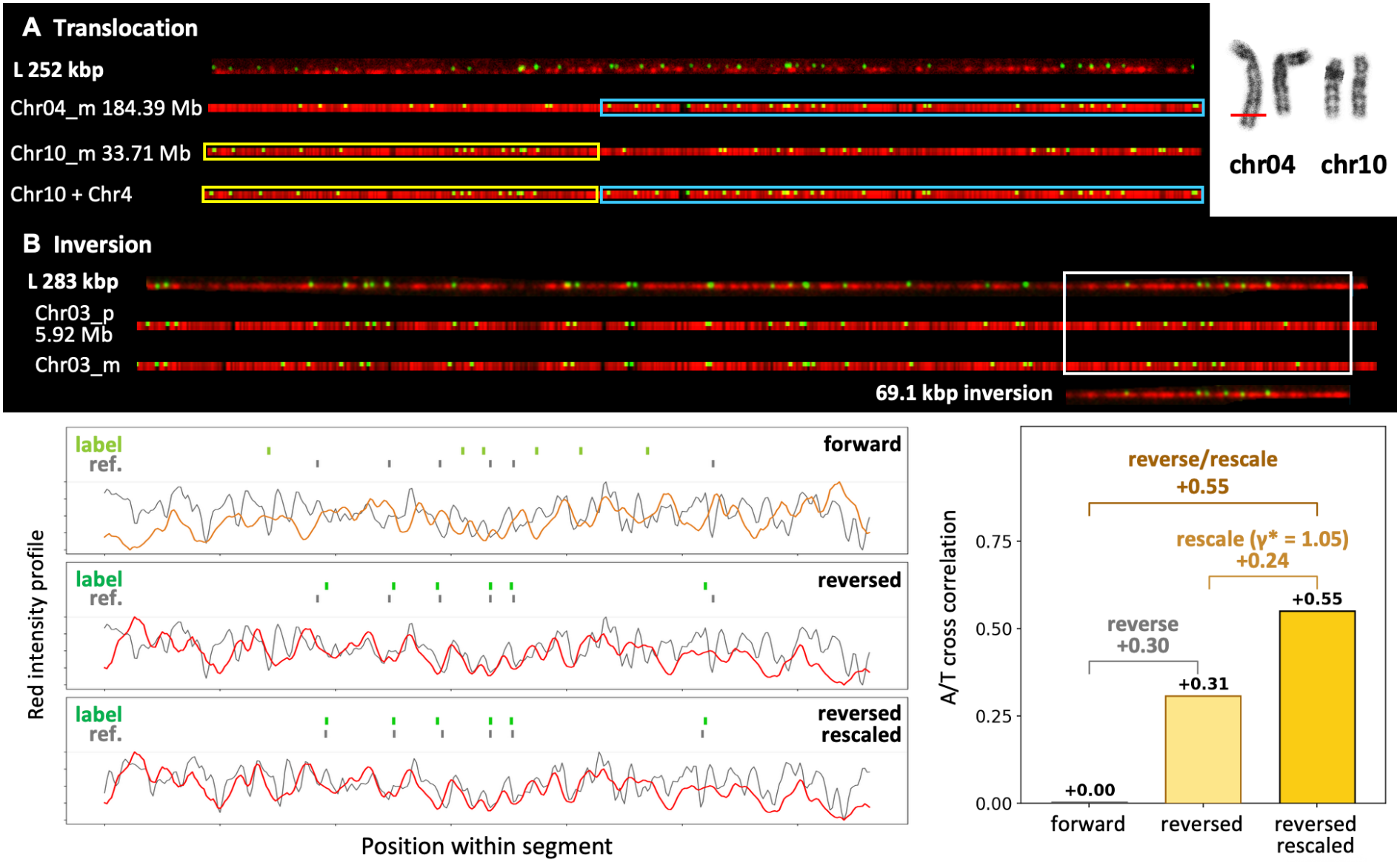
Single-molecule structural variant candidates in HG002. **(A) Translocation**: the left flank mapped to chr10 (yellow box), and the right flank mapped to chr4 (blue box), suggesting a t(4;10) translocation. A karyotype consistent with a t(4;10) translocation was observed in one of the 12 cells examined (Supplementary Figure S10). **(B) Inversion**: a 283-kbp molecule mapped to chromosome 3 at 5.92 Mb, but the segment outlined by the white box did not match the reference. Inverting the 69.1-kbp segment improved its agreement with the reference. The profiles illustrate the two-step adjustment involving segment reversal followed by local rescaling. For this segment, cc_r increased from 0.00 to 0.55. After reversal and local rescaling, the h_score for the 283-kbp molecule decreased from −13.13 to −21.80. The empirical p-value was calculated for the optimized inversion statistic T using 1,000 length-matched null segments subjected to the same bounded search over segment center, width, and local stretch factor (Supplementary Methods, “Inversion confidence test”).

This karyotypic pattern was observed in only one of the 12 karyotypes examined. Normal karyotypes were also observed (Supplementary Figure S10C), suggesting that the putative rearrangement may be restricted to a subpopulation of cells. The rearrangement could have arisen during serial propagation of the HG002 cell line in culture, although its origin remains uncertain. Supplementary Figure S11A provides a more detailed analysis of this molecule, and Supplementary Figure S11B presents an additional example of a putative intrachromosomal translocation within chromosome 1.

Figure 5B shows a candidate inversion identified in single-molecule DNA images. A 283-kbp molecule was aligned to 5.92 Mb on chr03_p as its top-ranked placement, with an h_score of −13.13; the corresponding maternal locus had an h_score of −10.16. At the molecule’s right end, however, neither the green-label pattern nor the red-intensity profile matched the corresponding reference pattern. Reversing the discordant 69.1-kbp segment substantially improved agreement with the reference in both channels. The red-profile cross-correlation of the 69.1-kbp boxed segment increased from 0.00 in the forward orientation to 0.55 after reversal and local rescaling. The inversion-associated improvement was supported by an empirical test using 1,000 length-matched null segments subjected to the same localization and rescaling procedure (P = 0.001; Supplementary Methods, “Inversion confidence test”). Consistent with this result, the h_score improved from −13.13 to −21.80 after reversal and local rescaling. Additional SV candidate molecules and the analysis are in Supplementary Figure S12.

## Discussion

Here, we introduced a TdT-mediated branch-labeling strategy that generates ssDNA nanostructures at sequence-specific target sites. These nanostructures are visualized by SEM and also produce bright fluorescence signals (Figure 1). By accommodating multiple reporter molecules at each target site, the branches amplify the signal and reduce missed detection, yielding a site-detection efficiency of 98.4% for λ DNA, substantially higher than those measured or reported for other methods (70–91%) [7,26]. This labeling principle supports two complementary single-molecule mapping methods based on SEM and optical microscopy.

We first used SEM to map sequence-specific target sites in genomic DNA from HG002 cells at the nanoscale. Label pairs separated by 44 nm and 70 nm were clearly resolved (Figure 2), corresponding to DNA intervals on the order of 100–200 bp. Resolving such closely spaced labels preserves positional information that would otherwise be lost through label merging in conventional optical imaging (Figure 2B). For example, three labels within a 1.3-kbp region appeared as a single, slightly broadened merged signal in the fluorescence image (Figure 2E). Of the 53 molecules analyzed, 48 were successfully aligned (91%), with a false-positive rate of 4.5 per Mb and a false-negative rate of 11.7% (Figure 2C). These errors and alignment failures may be attributable to structural variations, including translocations (Figure 2D). Despite its promise, SEM-based genome mapping remains limited by low throughput. Acquiring SEM images spanning the full length of a DNA molecule is time-consuming. Therefore, SEM-based genome mapping may be better suited to targeted, high-resolution analyses than to genome-wide mapping. Potential applications include the characterization of small circular DNA molecules, including mitochondrial DNA [65] and extrachromosomal circular DNAs (eccDNAs) [66–69], whose topology and closely spaced features are difficult to resolve by fluorescence imaging.

Fluorescence-based mapping, with its rapid image acquisition and automated workflows, may be better suited to achieving genome-wide coverage in humans [4]. However, reliably assigning individual DNA molecules to their genomic loci remains a central challenge. The statistical significance of an alignment reflects how unexpected the observed match is under a specified null model, but does not by itself establish the correctness or uniqueness of the genomic assignment [32]. Our simulation at optical resolution illustrates this distinction: molecules that passed the alignment threshold could still be assigned to loci different from those identified by SEM-based genome alignment (Figure 2). More stringent alignment thresholds may reduce ambiguous assignments but can also lead to the exclusion of a substantial fraction of the acquired data [70].

Increasing the information recovered from each molecule could therefore allow a larger fraction of the acquired data to be interpreted confidently. In fluorescence-based mapping, additional information could be obtained by combining labeling reactions with different sequence specificities, such as nickase- and methyltransferase-based approaches [2,24]. Such combinations would require compatible reaction conditions and distinguishable signals, enabling each labeling pattern to provide additional constraints on candidate genomic placements. In this study, we implemented this principle in hDOM by combining A/T-selective staining with TdT-branch labeling. The resulting A/T-dependent intensity profile helps distinguish loci with similar sparse-label patterns and provides orthogonal support for genomic assignments. Using both channels, hDOM produced alignments to the HG002 reference genome that met the alignment criteria for 96.8% of the 3,160 molecules. The false-positive label density was 5.5 labels per megabase, and the false-negative labeling rate was 18.1% (Figure 4). Using only the TdT-label channel, RefAligner yielded a similarly high pass rate (95.3%) for the same molecules. Yet for 12.8% of all molecules, both methods met the pass criteria but selected different top-ranked loci. In such cases, the A/T intensity profile gives hDOM an additional basis for distinguishing loci with similar TdT-label patterns.

Interpreting the observed errors and alignment failures requires consideration of both biological heterogeneity and technical limitations. We observed evidence of translocation, and karyotypic abnormalities detected in a subset of the examined cells appeared consistent with the rearrangement identified by molecular mapping (Figure 5). Candidate inversions were also observed. These findings suggest that structural heterogeneity within the cultured cell population may contribute to discrepancies between experimental maps and the reference genome. Even with complete and specific labeling, rearranged molecules may produce apparent errors or fail to align when the analysis assumes the reference genome structure.

Technical limitations of the labeling chemistry may also contribute to the observed errors. Although Nb.BssSI–TdT labeling achieved a site-detection efficiency of 98.4% for λ DNA (Figure 1), this high detection efficiency does not imply perfect labeling specificity, particularly when applied to cell-derived genomic DNA. Nb.BssSI can exhibit star activity at sequences resembling its canonical recognition site, CTCGTG, potentially generating unintended labels. Furthermore, TdT can extend accessible 3′-OH termini regardless of their origin. Pretreatment with ddNTPs blocks pre-existing 3′-OH termini before nickase treatment, but does not prevent unintended labeling at new 3′-OH termini generated by subsequent DNA breakage during the reaction. Complete and uniform access of the nickase, TdT, and other reaction components to all target sites is also difficult to ensure, particularly in cellular samples in an agarose gel, and incomplete access may contribute to missed labels.

A/T-selective staining introduces an additional source of uncertainty. Large differences in local A/T content can produce readily distinguishable fluorescence intensity patterns, whereas subtle differences may be difficult to resolve reliably [33]. Variation in staining between molecules further limits profile reproducibility and complicates comparison with reference patterns. Despite advances in A/T-selective staining, these limitations remain important considerations when using composition-dependent profiles alone to map complex genomes.

Extending A/T-selective contrast to SEM represents a potential direction for further development. The present method of SEM-based genome mapping does not provide an A/T-dependent contrast profile. Developing SEM-compatible contrast mechanisms that distinguish local sequence composition could complement TdT-branch labeling, combining nanoscale spatial resolution with two or more distinguishable molecular signatures. This integration could enable more detailed characterization of genomic structure and increase the sequence information recovered from individual molecules. Progress toward nucleotide-level readout, however, would require substantial improvements in labeling density, specificity, spatial resolution, and signal decoding.

The long-term goal of this work is to obtain reliable genomic information directly from images of individual long DNA molecules. Such an approach could complement sequencing technologies by providing long-range structural and sequence-dependent information and, with further development, support applications involving limited DNA input, including single-cell analysis. Achieving this goal requires reliable detection of sequence-specific sites and sufficient information to distinguish candidate genomic loci. TdT-mediated branch labeling enhances site detectability and supports two complementary imaging approaches: SGM resolves nanoscale label patterns and molecular architecture, while hDOM integrates discrete labels with continuous A/T-density profiles to strengthen placement confidence. This work provides a foundation for extracting richer and more reliable genomic information through single-molecule DNA imaging.

## Acknowledgements

We thank Jihye Yu and Suyeon Lee of the Sogang University Nanofab center for their technical assistance with SEM. We asked GPT-6.2 Astra to suggest changes to the manuscript’s language and formatting and reviewed its suggestions. We prompted Claude Code Fable 5.2 on Ubuntu Server to generate both the Python code and the PHP code used to display the results. We inspected the displayed results in Google Chrome.

## Author contributions

T.K.: Conceptualization, Investigation, Methodology, Writing—original draft; T.Y., G.P., and Y.K.: Investigation; T.Y., J.C., Y.S., and K.J.: Software; J.B.: Methodology, Software; C.N. and P.R.S.: Methodology; S.D., S.-H.S., K.-i.L., and J.H.L.: Conceptualization, Validation, Review & editing; K.J.: Supervision, Writing—review & editing. All authors reviewed and approved the manuscript.

## Supplementary data

Supplementary Data are available.

## Data availability

All data supporting the findings of this study are available within the article and its Supplementary Information. The analysis code is publicly available at https://github.com/jolaboffice/TdT. The HG002 v1.2 reference maps used for hDOM and SGM are deposited in Zenodo (https://doi.org/10.5281/zenodo.22929196). Additional SEM and fluorescence images are available from the corresponding author upon reasonable request. Bionano molecule data for HG002 were obtained from GIAB (ftp://ftp-trace.ncbi.nlm.nih.gov/ReferenceSamples/giab/).

