## Supplementary Information Files for "High-fidelity single-molecule DNA mapping via TdT-mediated branch labeling"

[1]Department of Chemistry, Sogang University, Seoul, 04107, Korea
[2]Center for Nano Materials, Sogang University; Seoul 04107, Korea
[3] School of Advanced Materials Science and Engineering, Sungkyunkwan University, Suwon 16419, Korea
[4]Department of Chemistry, Korea University, Seoul, 02841 Korea
[5]Department of Chemical and Biological Engineering, Sookmyung Women's University, Seoul, 04312, Korea
† These authors contributed equally to this work
* To whom correspondence should be addressed. Email: jokyubong@sogang.ac.kr
Correspondence may also be addressed to jhlee7@skku.edu


### Supplementary Information

#### Materials and Methods


- **Chemicals**
- **DNA agarose plug preparation**
- **Nanopore sequencing**
- **SA-EGFP**
- **Image analysis and mapping for SEM-based genome mapping (SGM)**
- **Human Dual Optical Mapping (hDOM)**
- **Maligner**
- **RefAligner**
- **Structural variants**
- **Comparison with Bionano Genomics Datasets**
- **Chromosome Preparation and G-banding**


#### Supplementary Figures


**Figure S1. Comparison of label intensities between TdT-mediated branch labeling and nick translation.**

**Figure S2. Genome-wide distribution of predicted Nb.BssSI labeling sites in the HG002 v1.2 assembly.**

**Figure S3. SEM-based genome mapping (SGM) analysis report.**

**Figure S4. RefAligner alignments of SGM molecules that passed, in order of decreasing $-\log_{10}P$.**

**Figure S5. SGM molecules that did not pass RefAligner alignment.**

**Figure S6. Examples of the simulated optical resolution maps generated from SEM data.**

**Figure S7. Null distribution of cc_rw × F1_g × coh_w scores for the molecule shown in Figure 3A.**

**Figure S8. hDOM analysis report.**

**Figure S9. Discordant placement of a DNA molecule by hDOM and RefAligner.**

**Figure S10. Karyotype analysis of the t(4;10) translocation shown in Figure 5A.**

**Figure S11. Translocation Candidate Molecules.**

**Figure S12. Inversion Candidate Molecules.**

### Materials and Methods

#### Chemicals

Terminal deoxynucleotidyl transferase (TdT), DNA polymerase I, dNTPs, and ddNTPs were purchased from Enzynomics (Daejeon, Korea). SYTOX™ Deep Red nucleic acid stain, streptavidin-conjugated quantum dots (SA-QD), and low-melting-point (LMP) agarose were purchased from Invitrogen (Thermo Fisher Scientific, Waltham, MA, USA). UranyLess EM stain was purchased from Electron Microscopy Sciences (Hatfield, PA, USA). Polyvinylpyrrolidone (PVP) was purchased from Sigma-Aldrich (St. Louis, MO, USA). Silicon wafers were purchased from Wafer Market (Yong-In, Korea), and glass coverslips were purchased from Paul Marienfeld GmbH & Co. KG (Lauda-Königshofen, Germany). N-trimethoxysilylpropyl-N,N,N-trimethylammonium chloride was purchased from Gelest (Morrisville, PA, USA). Biotin-dUTP was purchased from Jena Bioscience GmbH (Jena, Germany). Bacteriophage λ DNA, Nb.BssSI, proteinase K, RNase I, and β-agarase I were purchased from New England Biolabs (Ipswich, MA, USA). Tris was purchased from GeorgiaChem (Smyrna, GA, USA). EDTA, methanol, and glacial acetic acid were purchased from Duksan Pure Chemicals (Ansan, Gyeonggi-do, Korea). Colcemid was purchased from Roche Diagnostics GmbH (Mannheim, Germany). Ethidium bromide (EtBr) was purchased from Biosolution (Gyeonggi-do, Korea). Trypsin (0.25%), phenol red, Buffer Tablets “GURR”, and KaryoMAX™ Giemsa Stain were purchased from Gibco (Thermo Fisher Scientific, Waltham, MA, USA). Potassium chloride (KCl) was purchased from Merck (Darmstadt, Germany).

#### DNA agarose plug preparation

*λ DNA.* DNA solution of λ DNA (10 ng/μL, NEB) was prepared in 1×TE buffer (10 mM Tris, 1 mM EDTA, pH 8.0). Low-melting-point (LMP) agarose (2%) was melted at 65 °C for 20 min and cooled down to 42 °C for 5 min. The molten agarose and DNA solution were mixed at a 1:1 (v/v) ratio, dispensed onto parafilm and solidified at 4 °C for 30 min in a humid environment to form 2-μL DNA agarose plugs. λ DNA agarose plugs were equilibrated with the appropriate reaction buffer at each step.

*HG002 genome DNA.* The HG002 cell line, purchased from the Coriell Institute, was cultured in RPMI-1640 medium supplemented with 15% fetal bovine serum (Gibco), and Antibiotic-Antimycotic (Gibco). The density of grown HG002 cells was measured using hemocytometer (Marienfeld). The cells were harvested by centrifugation at 500 g for 5 min, washed with 1×PBS (NaCl 137 mM, KCl 2.7 mM, $Na_2HPO_4$ 10 mM, $KH_2PO_4$ 1.8 mM, pH 7.4), and resuspended to a density of $10^6$ cells/mL. The resuspended cells were mixed with 2% LMP agarose to make 2 μL cell agarose plugs. For each five plugs, 16 units of proteinase K were treated in 200 μL 0.5 M EDTA, 10 mM Tris buffer (pH 8.0) at 37°C overnight. After proteinase K treatment, agarose plugs were washed with 1xTE buffer and treated with RNase I. For each five plugs, 50 units of RNase I was used in a total volume of 50 μL for 3 hours at 37 °C. Finally, the genomic DNA plugs were washed with 1xTE for 20 min each at least four times.

#### Nanopore sequencing.

λ DNA was nicked and extended by TdT labeling with dCTP and biotin-dUTP. The ddNTP-based blocking step was omitted. To meet the input requirement of the sequencing kit, a 20 ng/μL DNA solution was mixed with an equal volume of 2% low-melting-point agarose to give 10 ng/μL plugs (5 × 2 μL, 100 ng DNA in total), and the amounts of Nb.BssSI in the branch-formation step were doubled. For agarose digestion, plugs were melted without dilution in 1× TE before β-agarase treatment. DNA samples prepared by TdT-branch labeling with dCTP were processed using the Rapid Sequencing Kit (SQK-RAD114) according to the manufacturer’s instructions. Libraries were loaded onto FLO-MIN114 (R10.4.1) flow cells and sequenced on a MinION Mk1B device using MinKNOW under standard conditions. Basecalling was performed using Dorado v2.1.2 (ONT) with the high-accuracy (hac@v6.0.0) mode with the R10.4.1 pore model, retaining move table information for downstream signal-level analysis. Reads were aligned to the reference genome using minimap2 [1].

#### SA-EGFP

*Streptavidin (SA)-EGFP plasmid construct.* The SA–EGFP fusion protein (~45.5 kDa) was prepared as previously described [2]. The plasmid was cloned using the AccuRapid™ Cloning Kit (Bioneer, Daejeon, Korea). The SA and EGFP gene was PCR-amplified from pET29b-H6_Streptavidin_sfGFP (Addgene plasmid #124296; http://n2t.net/addgene:124296; RRID: Addgene_124296) and pRSET-mSA-eGFP (Addgene plasmid #39862) [3], respectively, and assembled into pET-15b. The forward and reverse primers for EGFP gene amplification were 5′-GGCGGCTCTGGCGGCCCCGGGGTGAGCAAGGGCGAGGAGC-3′ and 5′-GCTTTGTTAGCAGCCGGATCCTTACTTGTACAGCTCGTCC-3′, respectively. The construct contained an NcoI restriction site and an N-terminal 6×His tag, a sequence encoding a GGSGG linker and an XmaI restriction site between the SA and EGFP coding regions, and a BamHI restriction site downstream of the stop codon. The complete amino acid sequence is provided below.

MGSSHHHHHHSSGLVPRGSMASMTGGQQMGAGITGTWYNQLGSTFIVTAGADGALTGTYESAVGNAESRYVL
TGRYDSAPATDGSGTALGWTVAWKNNYRNAHSATTWSGQYVGGAEARINTQWLLTSGTTEANAWKSTLVGH
DTFTKVKPSAASIDAAKKAGVNNGNPLDAVQQ**GGSGG**PGVSKGEELFTGVVPILVELDGDVNGHKFSVSGEGEG
DATYGKLTLKFICTTGKLPVPWPTLVTTLTYGVQCFSRYPDHMKQHDFFKSAMPEGYVQERTIFFKDDGNYKTRAE
VKFEGDTLVNRIELKGIDFKEDGNILGHKLEYNYNSHNVYIMADKQKNGIKVNFKIRHNIEDGSVQLADHYQQNT
PIGDGPVLLPDNHYLSTQSALSKDPNEKRDHMVLLEFVTAAGITLGMDELYK

*Expression and purification of the SA–EGFP fusion protein.* The SA–EGFP expression plasmid was introduced into Escherichia coli DH5α (Enzynomics, Daejeon, Korea). Following sequence verification, the plasmid was introduced into E. coli BL21(DE3) (Enzynomics, Daejeon, Korea) for protein expression. Transformed cells were cultured to an $OD_{600}$ of 0.6, and protein expression was induced with 1 mM IPTG overnight at 20 °C. Cells were then lysed by ultrasonication with pulse cycles of 20 s on and 15 s off for a total elapsed time of 20 min. The lysate was centrifuged at 10,000 × g for 10 min. Ni–NTA agarose resin was added to the supernatant and incubated on ice with shaking for 4 h. The mixture was then loaded onto a polypropylene column (Qiagen, Venlo, Netherlands). The resin was washed with 50 mL of wash buffer (50 mM $Na_2HPO_4$, 300 mM NaCl, and 20 mM imidazole, pH 8.0), and the protein was eluted with elution buffer (50 mM $Na_2HPO_4$, 300 mM NaCl, and 250 mM imidazole, pH 8.0). The purified protein was buffer-exchanged into 1× PBS (137 mM NaCl, 2.7 mM KCl, 10 mM $Na_2HPO_4$, and 1.8 mM $KH_2PO_4$, pH 7.4) and stored at −20 °C with glycerol at a final concentration of 50% (v/v).

#### Image analysis and mapping for SEM-based genome mapping (SGM)

*SEM image stitching.* SEM image tiles were stitched using stitching.py. Manually selected overlap points provided initial alignment, which was refined by maximizing normalized cross-correlation between image gradients within an image-specific translation range. Gradient-based registration reduced sensitivity to brightness differences associated with repeated electron-beam exposure [4].

*TdT branch identification and DNA backbone tracing.* Molecule endpoints and TdT branch points of each DNA molecule were manually marked as measurement points, and additional guide points were placed where needed to steer the trace along curved backbones. The dna_length_measurement.py script used scikit-image [5] to trace minimum-cost paths [6,7] with intensity-based weighting [8] and a gradient term. Image-processing and tracing settings were adjustable to accommodate image characteristics, and traced paths were visually inspected. Contour lengths between consecutive measurement points were converted using 2.7 nm/pixel and 0.34 nm/bp and exported as MAPS files.

*Simulated optical resolution.* Data MAPS files were generated from straight-line distances between consecutive measurement points using 0.9 × 0.34 nm/bp, assuming 90% stretching. To approximate fluorescence-microscopy resolution, the shortest internal fragment of ≤600 bp was iteratively merged with the shorter neighboring fragment in both molecular and reference maps, preserving terminal fragments and total map length. All programs for SGM are available on GitHub (https://github.com/jolaboffice/TdT).

#### Human Dual Optical Mapping (hDOM)

The hDOM program is available on GitHub (https://github.com/jolaboffice/TdT). This program was developed from our previous DOM program (https://github.com/jolaboffice/DOM) [9].

The hDOM_pipeline.py entry point processes a directory of two-channel molecule TIFFs to generate ranked alignments and visual reports.

```
> python hDOM_pipeline.py --molecules ~/path/clips --ref-map ~/path/ref_map --output ~/path/output
```

*Reference and image processing*. The supplied HG002 v1.2 reference comprises 47 sequence maps at 200 bp/pixel, stored as chr*.tif files alongside genome.maps for Maligner. A/T counts and Nb.BssSI recognition sites (CTCGTG and its reverse complement) define red and green profiles, respectively; both are Gaussian-smoothed ($\sigma = 1$ pixel), with square-root transformation of green. Maligner reference-label coordinates are snapped to the nearest motif start within 300 bp, retaining binned coordinates otherwise; image-based scoring retains the 200-bp grid.

For the data, green labels are detected using a random forest [10] with 400 trees, minimum leaf size 3 and probability threshold 0.5, using 12 intensity, shape, neighborhood and backbone-relative features. The supplied model was trained on 2,645 candidates from 91 molecules. Automated labels are snapped to nearby green peaks within ±4 pixels. User-supplied curated labels replace automated detections and bypass snapping, if needed. Both image channels and label coordinates are transformed onto a common backbone arc-length grid, for straightening. For correlation searching, green labels are reconstructed as equal-amplitude, width-dependent Gaussians.

*Candidate search and refinement.* Genome-wide FFT searching evaluates red Pearson correlation $r$ and green cosine similarity $c$ using $r \times c^2$ [9], across both orientations and 181–220 bp/pixel, using 5-bp coarse steps and 1-bp refinement near coarse scores within 0.01 of the best. Up to ten correlation-search candidates are combined with up to ten Maligner candidates. For hDOM, maligner_dp is configured to allow three consecutive query misses, six consecutive reference misses and rescaling of 0.82–1.18, with three alignments per reference.

Terminal trimming removes outermost labels or clamped clusters within 25 pixels of each end, preserving interior labels when possible; otherwise, the full terminal window is excluded. Maligner is rerun if at least two labels remain; usable results replace full-label candidates, which are retained otherwise. The label agreement $F1$ score [11] is

$$F1 = \frac{2M}{(2M + FP + FN)}$$

where $M$ denotes matches, and $FP$ and $FN$ denote unmatched molecular and reference labels, respectively. $F1$ uses untrimmed labels if trimming removes all labels. Reference-label intervals are restricted correspondingly. The red profiles remain untrimmed. Molecular labels are greedily matched one-to-one to reference-image peaks within 12 reference pixels (2.4 kbp).

Local red correlation is evaluated in 50-pixel windows every 25 pixels, with shifts of ±15 pixels in three-pixel steps. Let $C$ be the mean best-window correlation and $J$ be the mean absolute difference between optimal shifts of successive valid windows. Candidates are ranked by

$$S = F1 \times \max(C, 0) \times \max(0,1 - J/30)$$

The last term is a linear shift-consistency factor, penalizing abrupt changes in local alignment displacement. Refinement searches scales 0.905–1.080 in 0.025 increments and offsets ±5 kbp in 1-kbp steps around scale-adjusted endpoint/midpoint anchors. Offset is selected by $F1$, then scale by $\max(C, 0) \times F1$; the shift penalty is applied afterward. Candidates are consolidated by reference/1-Mb bin and molecular-length proximity. Placements overlapping cached N-runs ≥100 bp are excluded.

*Score calibration.* A null distribution of alignment scores is constructed by sampling 5,000 random reference positions. Reference entries are selected equally and valid starts uniformly, excluding both haplotypes of the top-ranked chromosome, with molecule-identifier-derived seeds. Each random reference position and candidate start is rescored across the same eight scales and both orientations, retaining the maximum correlation–F1–shift-consistency product without repeating candidate selection or offset refinement.

The sampled null scores are summarized by their mean and population standard deviation, which parameterize a normal distribution. To calculate the genome-wide placement score, 5,000 random alignments were generated for each molecule to obtain a null distribution of cc_rw × F1_g × coh_w values. The null distribution was fitted to a Gaussian distribution with mean ($m$) and standard deviation ($\sigma$). For a candidate alignment with an observed score $X$, a standardized score was calculated as

$$Z = \frac{X - m}{\sigma}$$

The one-sided upper-tail probability was then calculated as

$$P = 1 - \Phi(Z)$$

where $\Phi$ denotes the cumulative distribution function of the standard normal distribution. The hDOM placement score was defined as

$$h\_score = \log_{10}(P)$$

such that more negative h_score values indicate better-supported genomic placements. Supplementary Figure S7 shows a null distribution of cc_rw × F1_g × coh_w scores for the molecule shown in Figure 3A.

The reported log(P) is the base-10 logarithm of the upper-tail probability of the observed score under this model, rather than an empirical exceedance proportion. It is a model-based positional score, not a genome-wide error probability; extreme values depend on the assumed normal tail.

*Software and output*. The implementation described here uses Python, NumPy/SciPy, scikit-learn, CuPy , Maligner, RefAligner. Each molecule produces a molecule_name_matching_results.csv file containing ranked assignments and a molecule_name_view.html report, accessible through index.php?file=molecule_name on a local web server (Figure S8). QC flags are advisory unless --qc-filter is enabled.

*Label-error counting for hDOM*. Each detected label was paired with the nearest unpaired reference-map peak (200 bp/pixel reference image) within 12 pixels (2.4 kb); paired labels were counted as true positives (TP), unpaired labels as false positives (FP) and unpaired reference peaks as false negatives (FN), and the FN rate was calculated as

$$FN\ rate = \frac{FN}{TP + FN}$$

Two reference sites closer than the optical resolution can appear as a single label, in which case one of them is counted as FN although it was labeled [12]. To estimate this contribution, reference peaks were grouped by the distance to their nearest neighboring peak in the reference map. The fraction of matched peaks increased with this distance up to 2 kb and was constant between 2 and 3 kb (81–83%). Peaks with a nearest neighbor at 2–3 kb were therefore used as the baseline, and peaks with a nearest neighbor <2 kb as affected by limited resolution. With $N$ and $T$ the numbers of peaks and of matched peaks in each distance group, the baseline match rate $q$ is

$$q = \frac{T_{2-3\text{ kb}}}{N_{2-3\text{ kb}}}$$

and the number of FN attributable to unresolved sites <2 kb was estimated as

$$M = q \times N_{<2\text{ kb}} - T_{<2\text{ kb}}$$

The corrected FN rate is

$$FN\ rate_{corrected} = \frac{FN - M}{TP + FN}$$

Among the 2,766 molecules that passed the group-specific hDOM confidence thresholds (Figure 4A), the FN rate after correction for unresolved neighboring reference sites was 16.8%. This correction was applied only to label-error counting. FP counts and the total number of reference peaks were unchanged, and hDOM alignment, ranking, and h_score were unaffected.

#### Maligner

Maligner was obtained from GitHub (https://github.com/LeeMendelowitz/maligner) [13], and maligner_dp was compiled with g++ 9.4.0 on Ubuntu 20.04.6 LTS. The Python components, originally written for Python 2, were converted to Python 3 using 2to3 with manual corrections, and this version is available on GitHub (https://github.com/jolaboffice/DOM/tree/main/maligner). Reference maps were generated by in silico digestion of HG002 v1.2 at Nb.BssSI sites (C^TCGTG). Molecule MAPS files were aligned using maligner_dp with default alignment parameters.

```
> maligner_dp molecule.maps reference.maps > molecule_mal.txt
```

#### RefAligner

RefAligner (ref3.8.3-07-26-26) from Bionano Solve 3.8.3.2 (Bionano Genomics) was used. The reference was the same in silico Nb.BssSI (C^TCGTG) map of HG002 v1.2, converted to CMAP format with the boundary anchors excluded from the label sites. Molecule CMAP files were generated from the label positions detected by hDOM (pixel positions × 200 bp), with the outermost terminal label at each end trimmed. Molecules were aligned with RefAligner's built-in scoring defaults, keeping all molecules ≥ 80 kb regardless of label count (-minsites 1, -A 1) and reporting every alignment without a P-value cutoff (-T 1, -BestRef 0). For the 95 molecules with no reported alignment, the run was repeated with -S -1000, because the default score threshold (-S 0) discards alignments with Score ≤ 0. The top-scoring alignment of each molecule was taken as its RefAligner hit, and a hit was considered PASS at $-\log_{10}P \geq 4$.

```
>RefAligner -i molecule.cmap -ref reference.cmap -o molecule_ra -minlen 80 -minsites 1 -T 1 -A 1 -BestRef 0
```

#### Structural variants

Whole-molecule and flank placements for SV testing were taken from the PCC candidate alignments produced by the mapping pipeline. PCC placements were used instead of hDOM-ranked placements because the label cross-correlation cc_g used in these tests is sensitive to small placement offsets, and the locally windowed scoring used for hDOM ranking can leave such offsets between predicted and observed labels. These placements were fixed before the bounded junction or inversion-localization search.

*Translocation confidence test.* Support for a split-alignment breakpoint was assessed using a signature analogous to those used by structural-variant callers in long-read sequencing [14] and optical mapping [15]. Candidates showed a partial match to the initial reference locus. The matching and unmatched flanks were mapped separately to fix their respective loci. The junction was localized within ±10 kbp of the marked position by maximizing the sum of the two flanks’ backbone correlations to their own loci. At the selected junction, discontinuity was quantified separately for the red and green channels by comparing each flank’s fit at its assigned locus with the fit obtained by extending the other flank’s alignment across the junction. The red-channel fit metric (cc_r) was the Pearson correlation between the flank and reference A/T-intensity backbone profiles. The green-channel fit metric (cc_g) was the normalized cross-correlation between the flank and reference nick-label intensity profiles, calculated as cosine similarity without mean subtraction and bounded between 0 and 1. This was the same cc_g reported by the mapping pipeline. For each channel, the own-locus-minus-continuation differences were summed over both flanks to obtain cross_red and cross_green. Both statistics were required to be positive and individually significant at $\alpha = 0.05$ (intersection–union test, max (p_red, p_green) $\leq$ 0.05), and the two loci were required to be distinct. The representative result is shown in Figure S11.

The junction null distribution was generated as follows: 1,000 molecules longer than 120 kbp were drawn in random order without replacement. Each molecule was assigned a random initial junction with at least 60 kbp on either side. The flanks were independently assigned alignment placements sampled from the mapped pool, the junction was searched within the same ±10 kbp window used for the observed data, and cross_red and cross_green were recalculated. Because these loci were not obtained by mapping the flanks, this null calibrates the own-versus-continuation contrast and the junction search, but not the selection of flank loci by the mapping pipeline. Empirical p-values were calculated as

$$p = \frac{1 + m}{1 + n}$$

where $n$ is the number of null trials and m is the number of null statistics at least as large as the observed statistic [16]. The false-positive fraction within the calibration null was 0.10% (1/1,000). Repeated split-half evaluation (500 calibration and 500 evaluation trials; 2,000 random splits) yielded a mean false-positive fraction of 0.159% (2.5th–97.5th percentiles, 0–0.60%).

*Inversion confidence test.* Inversion candidates were evaluated by testing whether a DNA segment matched the reference better in the reversed orientation than in the forward orientation. This orientation contrast is consistent with the inverted-alignment signatures used by structural-variant callers in long-read sequencing [14] and optical mapping [15]. An inversion candidate was defined by two approximate breakpoints identified from the sparse-label pattern. For each candidate configuration, the segment was reversed by reflection about its midpoint. The forward and reversed A/T-intensity profiles were compared with the reference using the same genomic position and local stretch factor. The directional effect size, red_d, was defined as the difference between the two correlations:

$$\mathrm{red}_{\mathrm{d}} = \mathrm{corr}_{\mathrm{reversed}} - \mathrm{corr}_{\mathrm{forward}}$$

Because the sampling variability of correlation estimates depends on sample size [17], we calibrated the null distribution of red_d separately by segment length and defined the following length-calibrated score:

$$z = \frac{red_d - m_L}{q_{95,L} - m_L}$$

where $m_L$ and $q_{95,L}$ are the calibrated median and 95th percentile of $red_d$ for reference-consistent segments of length (L). Calibration used approximately 300 null segments per length over 8–80 kbp following green-label-based localization. The median curve was smoothed using a five-point moving average, and the 95th-percentile curve was constrained to be non-increasing with length. Calibration values were linearly interpolated between lengths and held at the nearest boundary value outside the calibration range; the denominator was bounded below by $10^{-3}$. This quantile-based normalization was intended to reduce preferential selection of short segments and is distinct from a conventional mean/standard-deviation z-score.

Localization combined green-label-based center selection with A/T-profile-based length refinement. For the candidate inversion segment, the local alignment scale was set to γ times the scale obtained from whole-molecule alignment, where γ ranged from 0.85 to 1.15 in increments of 0.025. This factor allowed local stretching or contraction about the segment center. For each γ, localization proceeded in two stages. First, with the initial segment length held fixed, the center was selected to maximize the Gaussian-weighted overlap between reversed label positions and reference label sites. Second, with that center and γ fixed, the segment boundaries were moved symmetrically inward or outward to identify the length that maximized z. The center and half-length were scanned in 200-bp (single-pixel) increments. Both breakpoints were constrained to remain within ±10 kbp of their initial positions, and the set of labels enclosed by the segment was preserved. These two stages were repeated for every γ value, with the center selected anew at each γ. The configuration with the highest z across all evaluated γ values was retained, and its z value was used as the test statistic T.

Statistical significance was evaluated using a cross-molecule null distribution of T generated from reference-consistent molecules, excluding structural-variant candidate molecules regardless of their final call. Null windows were matched to the candidate’s initial segment length, with null distributions cached in 2-kbp initial-length bins. Each null distribution comprised 1,000 windows sampled without replacement from non-overlapping windows containing at least one label and lying at least 10 kbp from either molecule end. Each window underwent the same center selection, symmetric length adjustment, stretch search, and length normalization as the candidate. The null distribution therefore calibrated the maximized statistic T for this bounded localization procedure.

The empirical p-value was calculated as:

$$p_T = (1 + k)/(1 + n)$$

where $n$ is the number of null windows and $k$ is the number with $T$ greater than or equal to the observed value [16]. An inversion candidate was supported when ($p_T \leq 0.05$) and $red_d$ was positive at the configuration that maximized $z$. The results are shown in Figure 5B and Figure S12.

Null windows contained at least one label, but label count was not otherwise matched. Calibration was therefore conditional on initial segment length rather than on the candidate’s label count.

Calibration of the T-based test was assessed in six initial-length strata spanning approximately 12–73 kbp, with 1,000 null scores per stratum after candidate exclusion. Repeated split-half evaluation used

500 scores for calibration and the remaining 500 for testing over 2,000 random splits. The mean false-positive rate at $p\_T \leq 0.05$ ranged from 4.94% to 5.00% across strata. These were window-level checks within the empirical null, without applying the additional positive-red_d criterion; they did not assess the full candidate-selection pipeline or generalization to independent molecules.

#### Comparison with Bionano Genomics Datasets

Raw HG002 (GM24385) Bionano molecule files (BNX) were obtained from the Genome in a Bottle (GIAB) Consortium [18], including Saphyr molecules labeled with DLE-1 and Irys molecules labeled by Nt.BspQI nick translation.

Nt.BspQI–Taq pol (GIAB): https://ftp-trace.ncbi.nlm.nih.gov/ReferenceSamples/giab/data/AshkenazimTrio/HG002_NA24385_son/BioNano/all.bnx

DLE-1 (GIAB): https://ftp-trace.ncbi.nlm.nih.gov/ReferenceSamples/giab/data/AshkenazimTrio/analysis/Bionano_haplotype_SV_DLS_06172019/AJ_raw_data/GM24385_DLE1/

For each GIAB dataset, 3,160 molecules ≥80 kb were randomly sampled, matching the number and minimum length of the hDOM dataset. In silico reference maps for DLE-1 (CTTAAG) and Nt.BspQI (GCTCTTC) were generated from HG002 v1.2. All three datasets were aligned using RefAligner (release rel3.8.3-07-26-26-rel, distributed with Bionano Solve v3.8.3.2; Bionano Genomics) [19].

#### Chromosome Preparation and G-banding

*EtBr treatment.* HG002 cells (5 mL) were treated with ethidium bromide (EtBr) at a 1:1,000 dilution. EtBr (5 μL) was added to the cell suspension, followed by incubation at 37°C for 1 h in a mammalian cell incubator.

*Metaphase arrest.* Following EtBr treatment, metaphase arrest was induced using colcemid. Colcemid (25 μL) was added to 5 mL of HG002 cell suspension at a 1:200 dilution. The cells were incubated at 37°C for 15 min in a mammalian cell incubator to arrest dividing cells at metaphase.

*Hypotonic treatment.* A 0.075 M KCl solution was prepared and prewarmed to 37°C in a water bath. Following colcemid treatment, the cell suspension was centrifuged at 400 × g for 4 min at 20°C. The supernatant was removed, leaving approximately 1 mL of residual solution. Prewarmed 0.075 M KCl solution (2 mL) was then added dropwise, and the cell pellet was gently resuspended by pipetting. An additional 13 mL of 0.075 M KCl solution was added to the cell suspension, followed by incubation at 37°C for 30 min to induce hypotonic swelling and facilitate chromosome spreading.

*Cell fixation.* Following hypotonic treatment, cells were fixed using methanol/glacial acetic acid fixative at a ratio of 5:2. The fixative (2 mL) was initially added to the cell suspension, followed by gentle mixing. The cell suspension was then centrifuged at 400 × g for 4 min at 20°C, and the supernatant was removed while approximately 1 mL was retained. Fresh fixative (2 mL) was added dropwise, followed by an additional 4 mL of fixative, and the cell pellet was gently resuspended. The suspension was incubated at room temperature for at least 20 min. This fixation and washing procedure was repeated twice to remove residual cellular components and replace the fixative. Following the final fixation step, the cell suspension was centrifuged at 400 × g for 4 min at 20°C, and the supernatant was removed while approximately 1 mL was retained. The resulting cell pellet was resuspended in an appropriate volume of fixative according to the amount of collected cells.

*Metaphase chromosome slide preparation.* G-banding analysis was performed using the trypsin-Giemsa staining method based on the protocol described by Binz et al. (2024) [20]. Fixed cell suspensions were gently resuspended, and fresh methanol:glacial acetic acid (5:2, v/v) was added until the suspension appeared slightly cloudy. The cell suspension was then applied dropwise (3–4 drops) onto clean microscope slides held at approximately a 45° angle. The slides were allowed to dry gradually and evenly at room temperature. For conventional cytogenetic analysis, the prepared slides were aged by baking at 60°C for 2–18 h or at 90–95°C for 20–60 min prior to G-banding.

*Giemsa staining and G-banding.* Briefly, aged chromosome slides were treated with trypsin for less than 1 min and subsequently rinsed in Tyrode's solution to terminate enzymatic digestion. The slides were then stained with Giemsa working solution for approximately 5 min, rinsed with reagent-grade water, and dried with compressed air. The resulting metaphase spreads were examined by light microscopy for chromosome morphology and G-banding patterns.

### Supplementary Figures

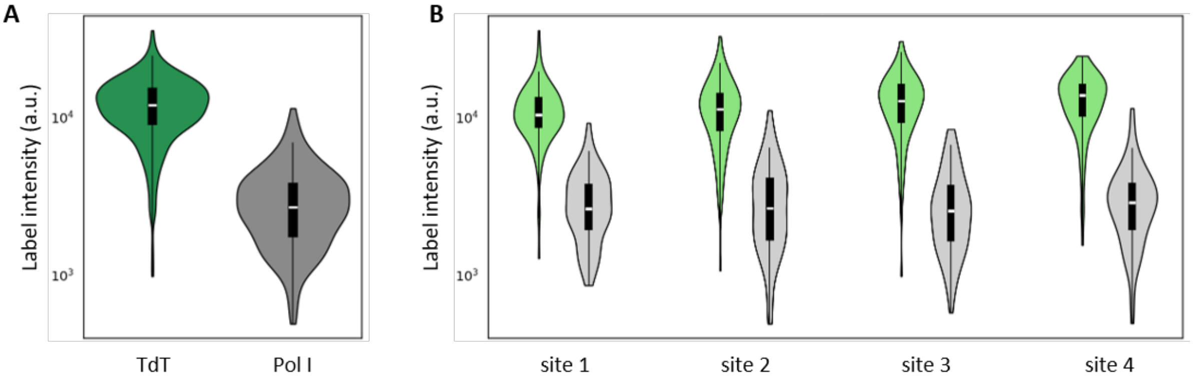



**Figure S1. Comparison of label intensities between TdT-mediated branch labeling and polymerase-mediated labeling of nick-translation.** Integrated label intensities ($A \cdot \sigma \cdot \sqrt{2\pi}$ from a 1D Gaussian fit to the row-summed, background-subtracted profile) were analyzed at four resolvable Nb.BssSI sites (sites 1–4) following TdT-mediated branch labeling or DNA polymerase I–mediated nick translation. 430 labels from 121 molecules by nick-TdT reaction (109, 109, 101, and 111 labels for each site 1–4, respectively) and 400 labels from 117 molecules by nick-PolI reaction (115, 88, 90, and 107 labels for each site 1–4, respectively) were analyzed. Only molecules within 800 pixels of the center of the 2048 × 2048 field of view were analyzed. Violins show kernel density estimates, and the inner boxes show the interquartile range with 1.5×IQR whiskers and the median (white line). (A) TdT-mediated branch labels had a higher median intensity and lower relative variability (CV) than nick-translation labels. The median intensity and coefficient of variation (CV) were 11,923 and 0.41, respectively, for TdT-mediated branch labels, compared with 2,700 and 0.58 for nick-translation labels. (B) The same trend was observed at all four sites. The median intensities (CVs) of TdT-mediated branch labels at sites 1–4 were 10,408 (0.41), 11,258 (0.45), 12,746 (0.40), and 13,754 (0.37), respectively; the corresponding values for nick-translation labels were 2,649 (0.51), 2,662 (0.63), 2,563 (0.59), and 2,898 (0.58), respectively.

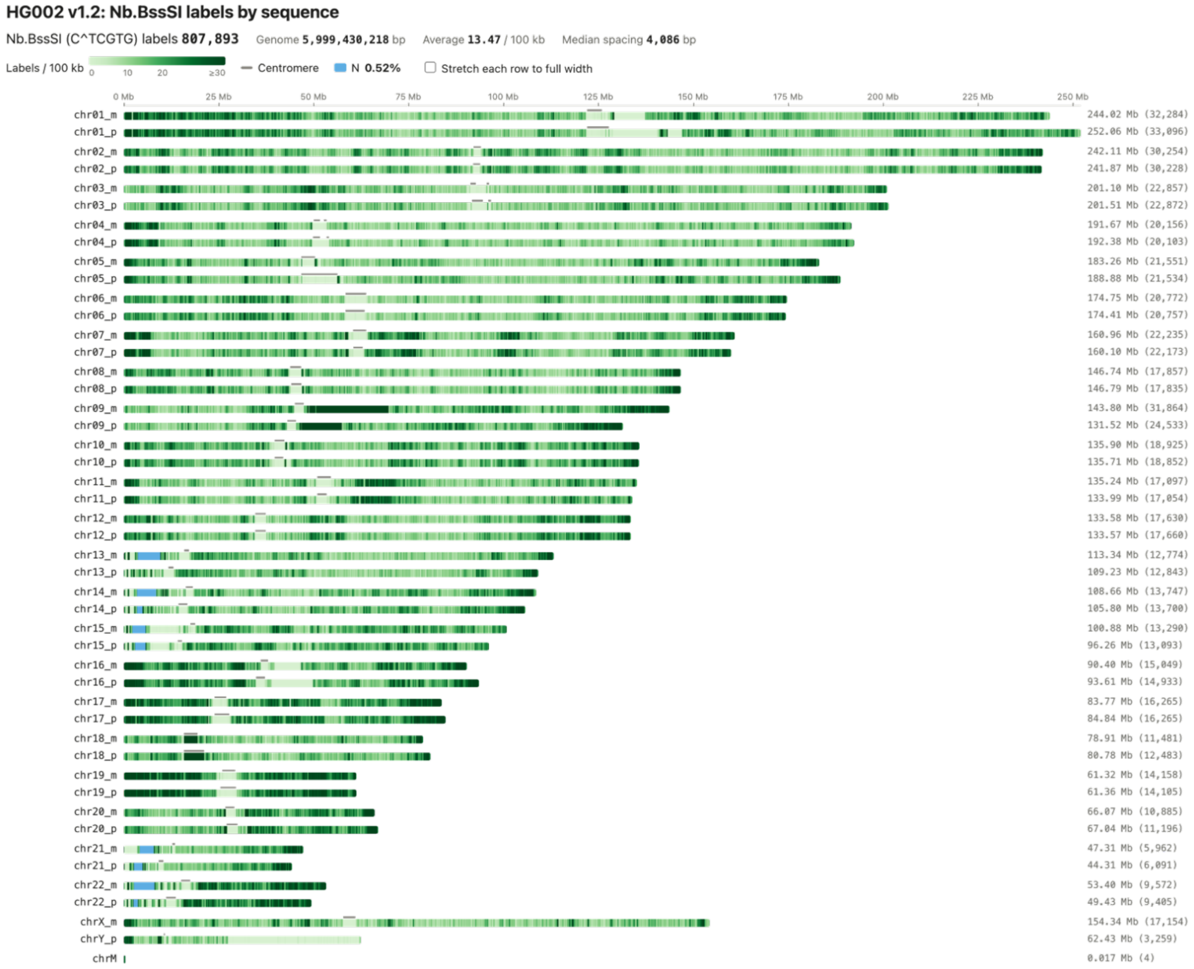


**Figure S2. Genome-wide distribution of predicted Nb.BssSI labeling sites in the HG002 v1.2 assembly.** A total of 807,893 labeling sites were predicted, with an average density of 13.47 sites per 100 kb and a median inter-site spacing of approximately 4 kb. The assembly spans approximately 6 Gb (5,999,430,218 bp), with ambiguous bases (Ns) accounting for 0.52% of the sequence. Each row represents a chromosome haplotype sequence, aligned by genomic coordinate. Green shading indicates labeling-site density in 100-kb windows, with darker shades denoting higher densities. Centromeres are indicated by gray bars above the corresponding sequences, and blue regions denote ambiguous bases (Ns). Sequence lengths and total labeling-site counts are shown on the right. The visualization is implemented as a PHP-based web page that can be viewed through a local web server.

### SGM Analysis Report · RefAligner

1 / 3 ◀ ▶

**File:** QD002 (132.2 kbp, 21 labels) hDOM fail RA PASS ≡ Index

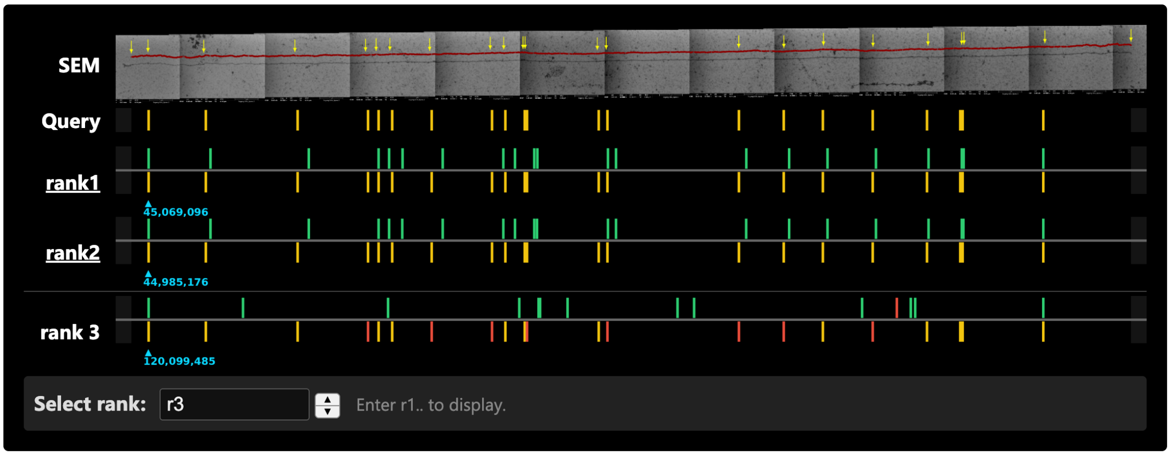


#### Matching Results

| rank | chromosome | method | aligned_bp | dir | scale | label | matched | FP | FN | F1 | -log10P |
|---|---|---|---|---|---|---|---|---|---|---|---|
| **r1** | **chr19_p** | **RA** | **45,069,096** | **1** | **1.01** | **21** | **21** | **0** | **0** | **1.00** | **25.783** |
| **r2** | **chr19_m** | **RA** | **44,985,176** | **1** | **1.01** | **21** | **21** | **0** | **0** | **1.00** | **25.779** |
| r3 | chr09_p | RA | 120,099,485 | 1 | 0.61 | 21 | 13 | 8 | 1 | 0.74 | 5.738 |

**Figure S3. SEM-based genome mapping (SGM) analysis report for RefAligner alignments.** The report shows an SEM image of DNA molecule QD002 (132.2 kbp, 21 labels), its query label map, and the two highest-ranked reference alignments. Yellow and green vertical marks indicate query and reference label positions, respectively. Both top-ranked alignments (chr19_p and chr19_m) match all 21 query labels and have an F1 score of 1.00. The “Select rank” control displays an additional alignment, shown here for rank 3 (chr09_p). The matching-results table lists each candidate’s rank, chromosome assignment, alignment method, reference coordinate, orientation, scale factor, label count, matched labels, false positives (FP), false negatives (FN), F1 score, and $-\log_{10}(P)$.

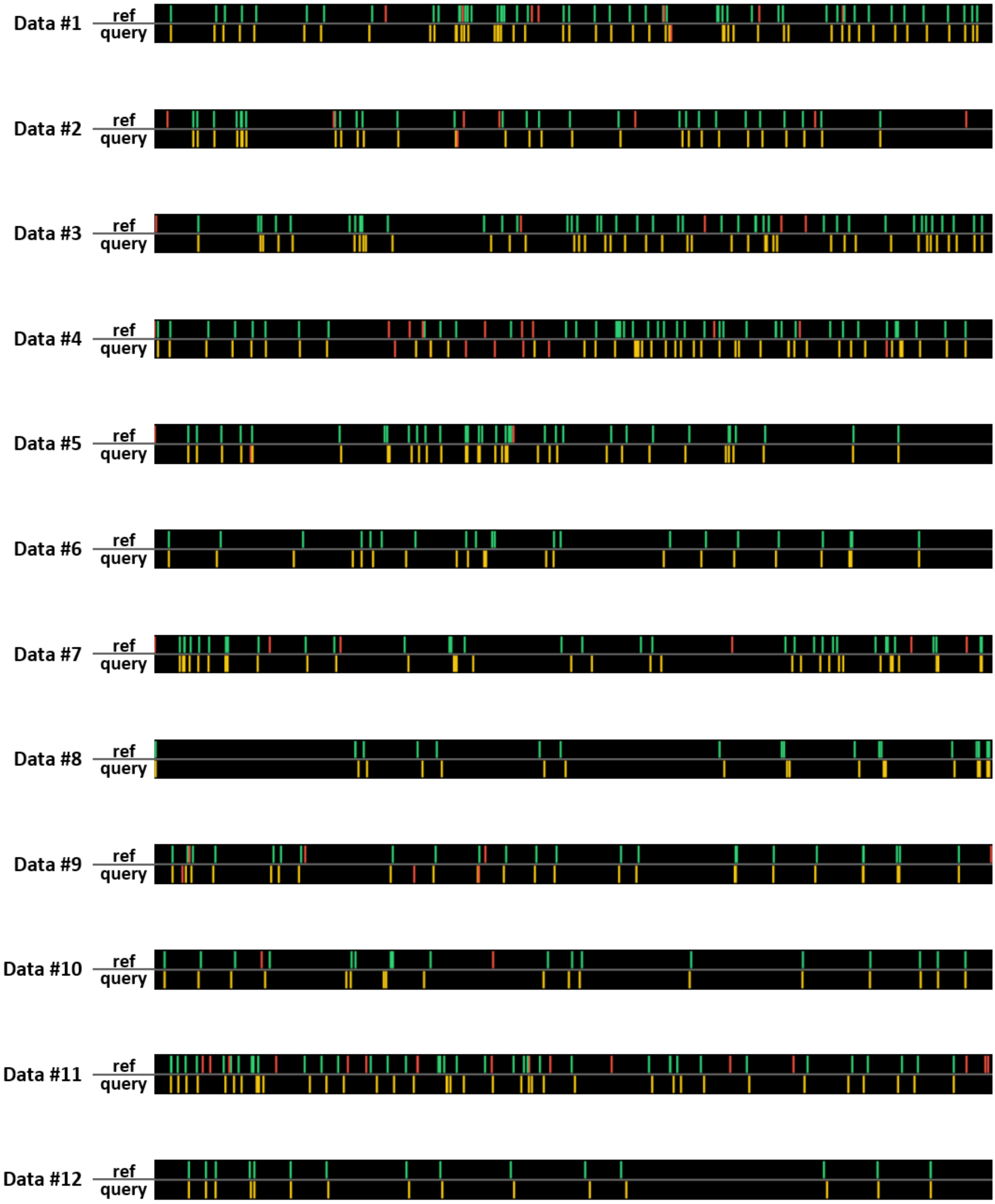

Data #1 ref query
Data #2 ref query
Data #3 ref query
Data #4 ref query
Data #5 ref query
Data #6 ref query
Data #7 ref query
Data #8 ref query
Data #9 ref query
Data #10 ref query
Data #11 ref query
Data #12 ref query

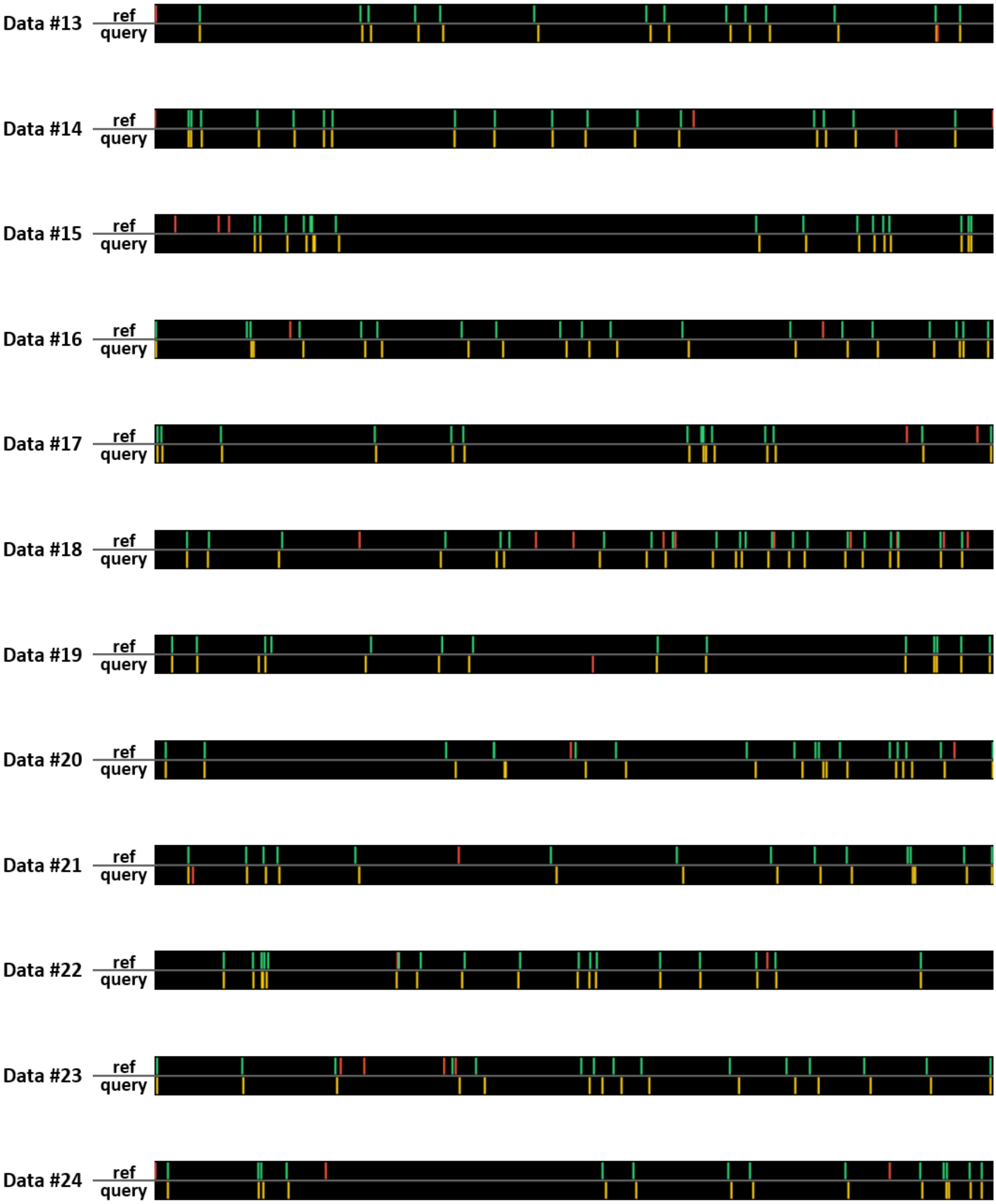

Data #13 ref query
Data #14 ref query
Data #15 ref query
Data #16 ref query
Data #17 ref query
Data #18 ref query
Data #19 ref query
Data #20 ref query
Data #21 ref query
Data #22 ref query
Data #23 ref query
Data #24 ref query

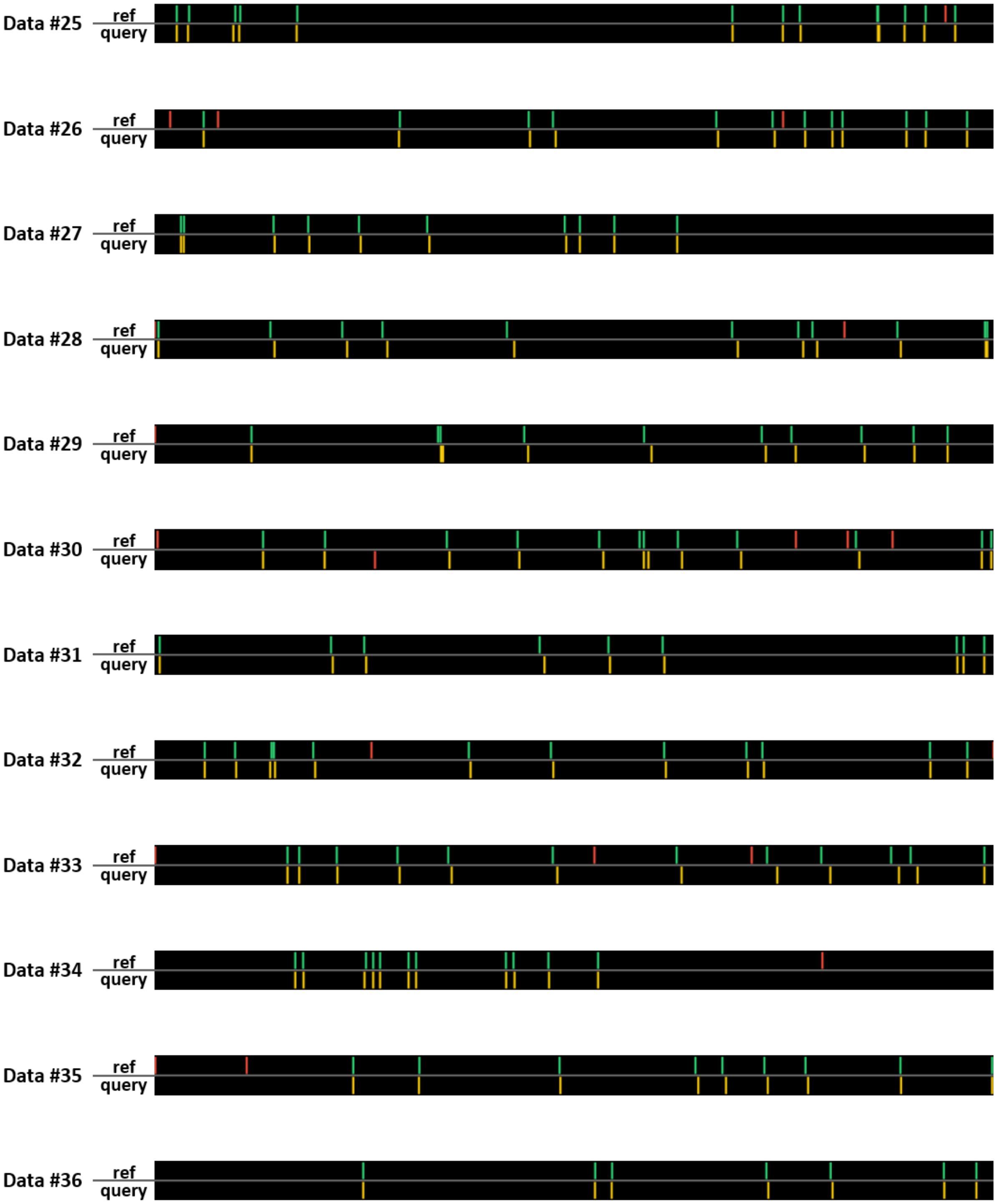

Data #25
ref
query
Data #26
ref
query
Data #27
ref
query
Data #28
ref
query
Data #29
ref
query
Data #30
ref
query
Data #31
ref
query
Data #32
ref
query
Data #33
ref
query
Data #34
ref
query
Data #35
ref
query
Data #36
ref
query

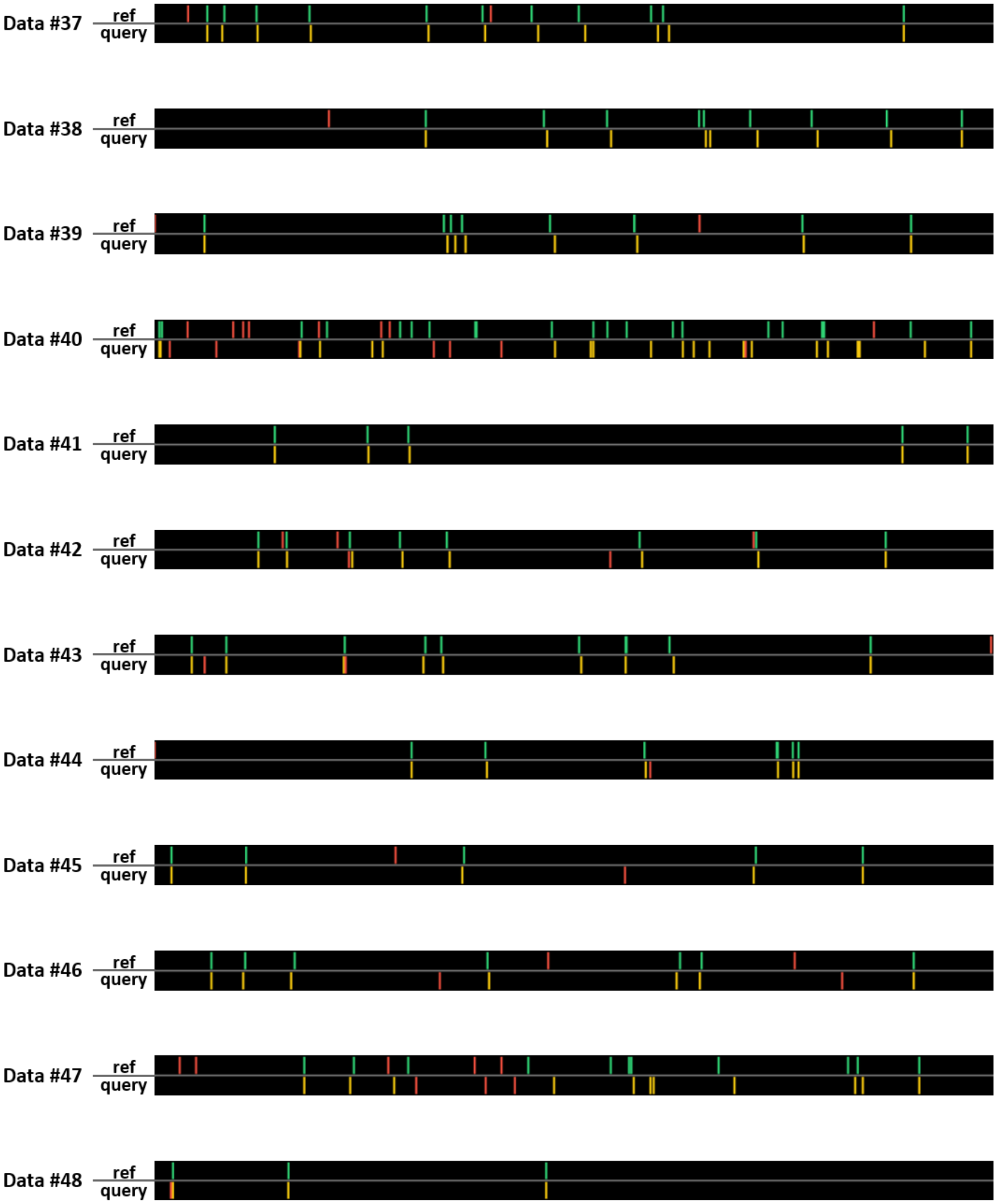


**Figure S4. RefAligner alignments of the SGM molecules that passed, in order of decreasing $-\log_{10}P$**. Each strip shows the rank-1 alignment of one of the 48 molecules that met the default RefAligner pass threshold ($-\log_{10}P \geq 4$; Data #1–48). The same 48 molecules passed when alignments were evaluated using the length-adjusted alignment statistic, $S = (P \times 6 \times 10^{9})/L$. Alignments passed if S was $\leq 2$ for autosomes or $\leq 1$ for sex chromosomes. The corresponding $-\log_{10}P$ cutoff varied with molecule length and ranged from 3.95 to 4.65. The upper track shows reference labels placed by the offset and stretch of the alignment (green, aligned; red, not aligned), and the lower track shows query labels on the molecule axis (yellow, aligned; red, not aligned). Alignments were computed with RefAligner (-minsites 1 -A 1 -S 0 -T 1 -res 0.2 -resSD 0.043) against the HG002 v1.2 in silico Nb.BssSI map; molecule ends were not used as labels. $-\log_{10}P$: #1 (45.87); #2 (35.14); #3 (34.46); #4 (31.20); #5 (27.75); #6 (25.78); #7 (25.72); #8 (24.83); #9 (22.35); #10 (22.13); #11 (21.80); #12 (21.33); #13 (20.87); #14 (20.72); #15 (19.54); #16 (18.82); #17 (17.56); #18 (17.29); #19 (16.88); #20 (16.75); #21 (16.71); #22 (16.61); #23 (15.95); #24 (15.22); #25 (15.08); #26 (15.06); #27 (14.87); #28 (13.88); #29 (13.78); #30 (13.72); #31 (13.09); #32 (13.06); #33 (12.98); #34 (12.86); #35 (12.84); #36 (12.13); #37 (11.17); #38 (10.78); #39 (10.38); #40 (9.40); #41 (9.34); #42 (9.17); #43 (8.36); #44 (8.01); #45 (6.82); #46 (5.86); #47 (5.31); #48 (5.19).

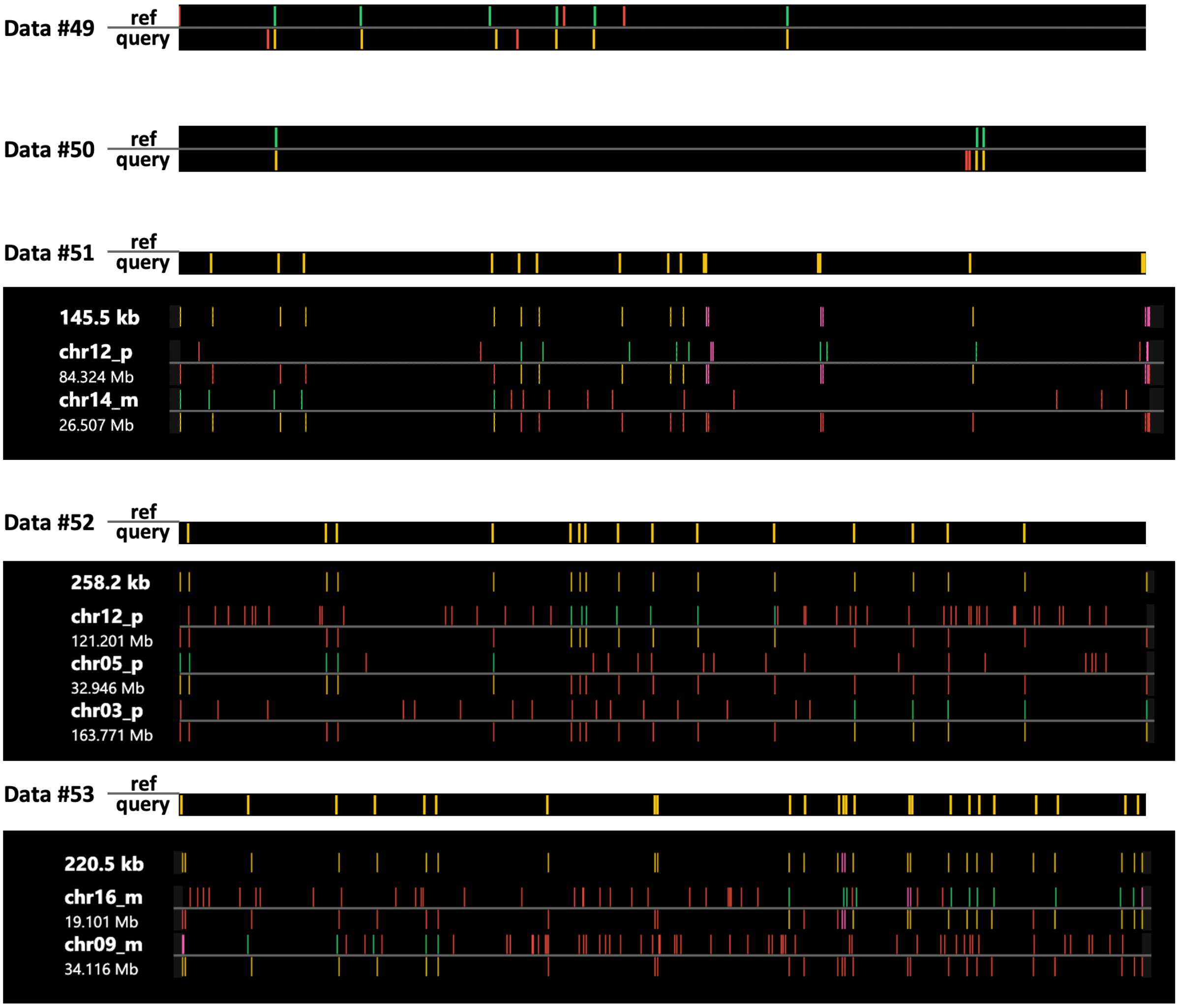


**Figure S5. SGM molecules that did not pass RefAligner alignment, in order of decreasing $-\log_{10}P$**. Data #49 ($-\log_{10}P = 3.83$) and #50 (2.63) show rank-1 alignments below the threshold of 4. For data #51–53, no alignments were reported by RefAligner; the maps beneath these molecules show tentative arrangements constructed from partial alignments, assuming a translocation. Colors and alignment settings are as in Figure S4.

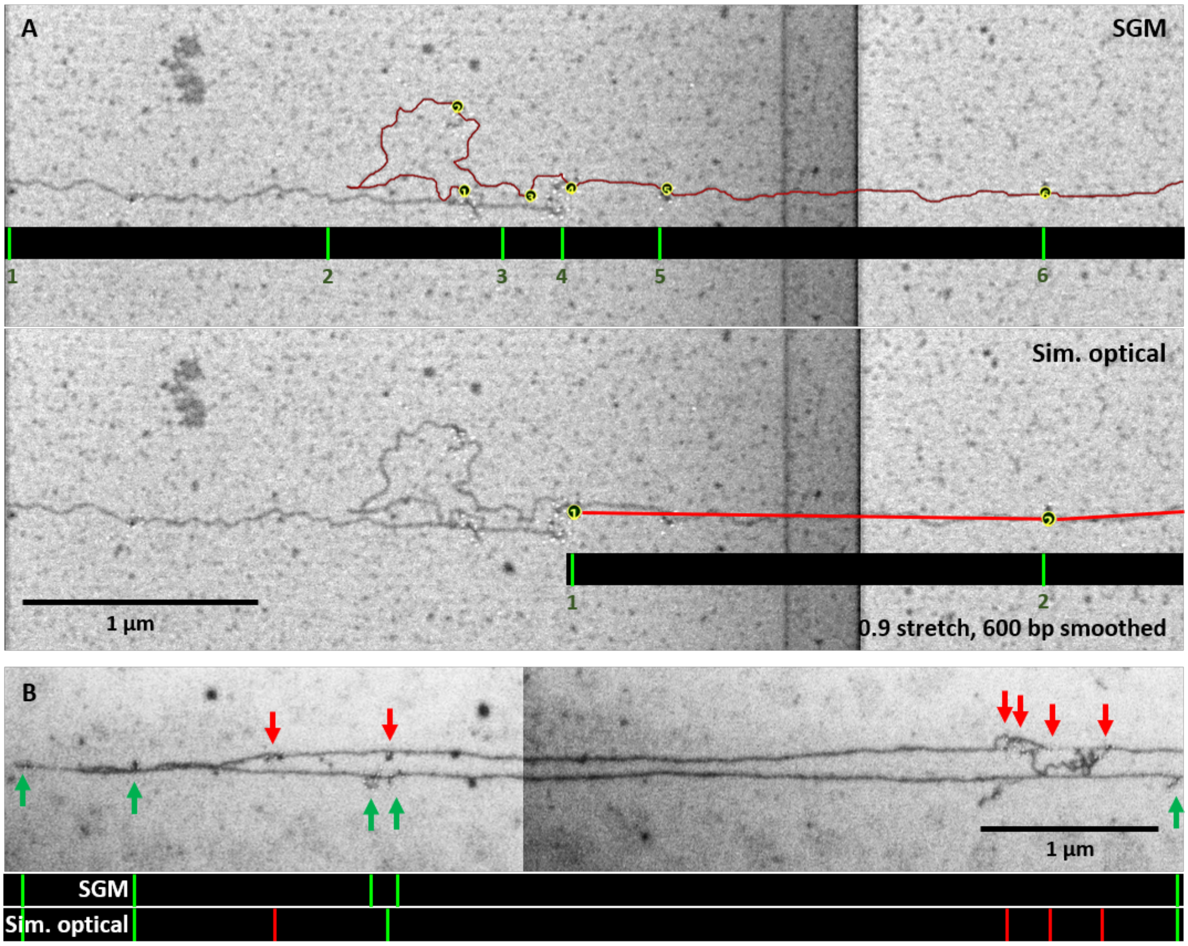



**Figure S6. Examples of the simulated optical-resolution maps generated from SEM data.** (A) The traced DNA molecule (dark red) and the TdT-mediated ssDNA branch labels (numbers) in the SGM data are shown at the top. The SGM map and corresponding simulated optical-resolution map derived from each SEM image are shown as black strips beneath the DNA molecule. (B) A folded DNA molecule deposited on a silicon wafer is shown at the top. The upper and lower overlapping DNA segments can be distinguished by SEM, enabling the correct SGM map to be generated. In the simulated optical-resolution map representation, the overlapping segments are treated as unresolved and projected onto a single linear map, producing misplaced labels, as illustrated below the SEM image. This example illustrates the consequences of the assumed overlap and resolution in the simulation.

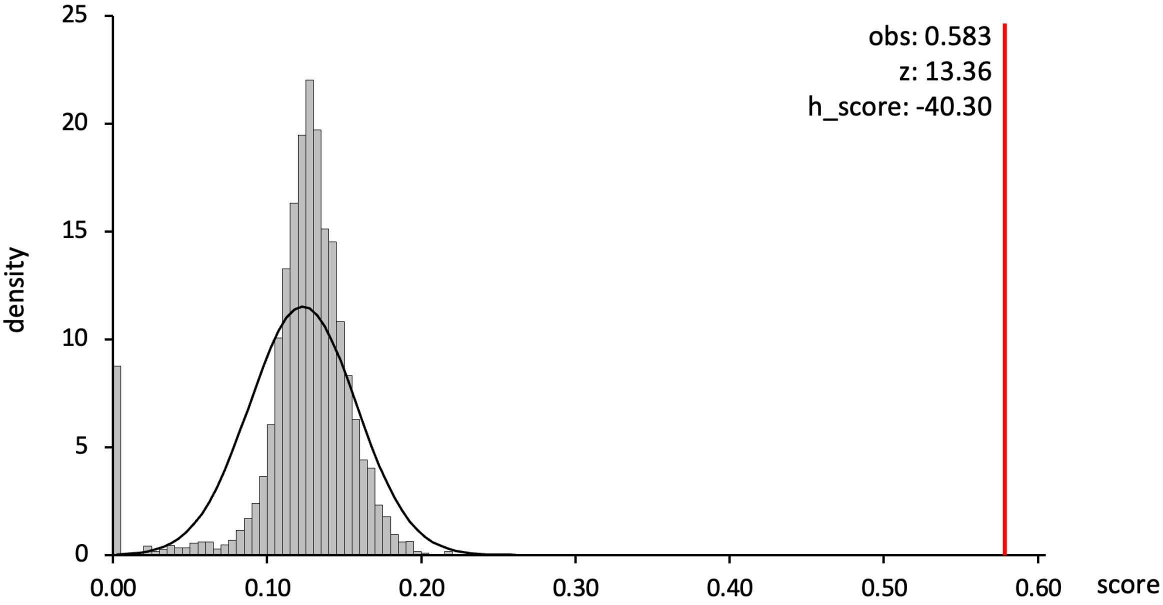


**Figure S7. Null distribution of cc_rw × F1_g × coh_w scores for the molecule shown in Figure 3A.** Gray bars show the probability density of scores obtained from 5,000 random alignments, and the black curve represents the fitted Gaussian distribution. The red vertical line indicates the observed score (0.583), corresponding to a z-score of 13.36 and an hDOM placement score (h_score) of −40.30. The h_score is defined as $\log_{10}(P)$, where P is the one-sided upper-tail probability under the fitted Gaussian null distribution.

**File:** 0128_0_1_samevec.tif (377.8 kbp) ☰ Index

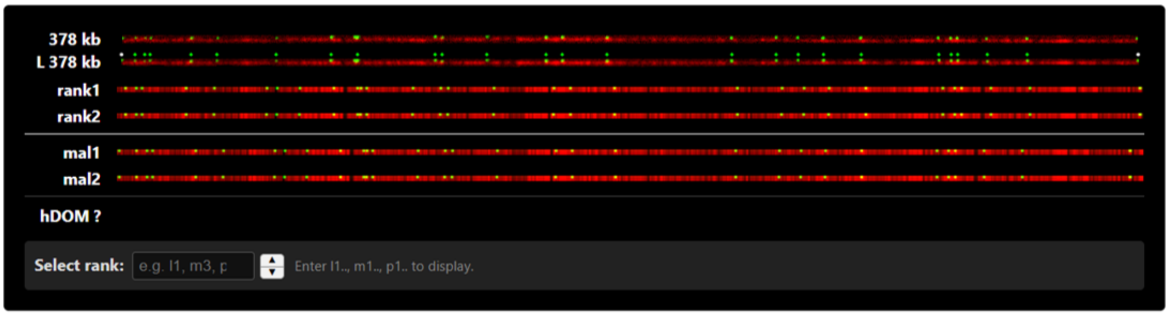


#### Matching Results

| rank | chromosome | method | aligned_bp | dir | scale | cc_r | cc_g | cc_rg2 | cc_rw | F1_g | coh_w | h_score |
|---|---|---|---|---|---|---|---|---|---|---|---|---|
| **rank1** | **chr15_p** | **hDOM** | **80,259,200** | **1** | **0.95** | **0.46** | **0.51** | **1.2e-1** | **0.57** | **0.88** | **0.85** | **-32.31** |
| **rank2** | **chr15_m** | **hDOM** | **84,883,809** | **1** | **0.95** | **0.45** | **0.51** | **1.2e-1** | **0.56** | **0.88** | **0.84** | **-30.58** |
| rank3 | chr05_m | hDOM | 54,931,033 | 1 | 1.08 | -0.01 | 0.20 | 0.0e+0 | 0.40 | 0.65 | 0.68 | -2.37 |
| **rank** | **chromosome** | **method** | **aligned_bp** | **dir** | **scale** | **label** | **matched** | **FP** | **FN** | **F1** | **sizing** | **m_score** |
| **m1** | **chr15_p** | **mal** | **80,255,310** | **1** | **0.97** | **24** | **24** | **0** | **5** | **0.91** | **8.07** | **-38.69** |
| **m2** | **chr15_m** | **mal** | **84,879,809** | **1** | **0.97** | **24** | **24** | **0** | **5** | **0.91** | **8.07** | **-38.69** |
| m3 | chr18_m | mal | 71,695,613 | 1 | 0.93 | 24 | 21 | 3 | 19 | 0.66 | 47.86 | -6.20 |
| **Other ranks** | | | | | | | | | | | | |
| **rank** | **chromosome** | **method** | **aligned_bp** | **dir** | **scale** | **cc_r** | **cc_g** | **cc_rg2** | **cc_rw** | **F1_g** | **coh_w** | **h_score** |
| rank4 | chr01_p | hDOM | 205,478,428 | 1 | 0.91 | 0.17 | 0.15 | 4.0e-3 | 0.40 | 0.59 | 0.70 | -1.80 |
| rank5 | chr03_m | hDOM | 119,637,163 | 1 | 1.05 | 0.03 | 0.21 | 1.0e-3 | 0.42 | 0.54 | 0.71 | -1.68 |
| rank6 | chr03_p | hDOM | 120,127,546 | 1 | 1.05 | 0.02 | 0.24 | 1.0e-3 | 0.40 | 0.57 | 0.70 | -1.58 |
| rank7 | chr09_p | hDOM | 110,296,803 | -1 | 0.93 | -0.02 | 0.27 | 0.0e+0 | 0.38 | 0.58 | 0.72 | -1.52 |
| rank8 | chr18_m | hDOM | 71,703,333 | 1 | 0.91 | 0.02 | 0.12 | 0.0e+0 | 0.37 | 0.58 | 0.70 | -1.26 |
| rank9 | chr03_m | hDOM | 105,931,255 | -1 | 1.05 | 0.01 | 0.11 | 0.0e+0 | 0.41 | 0.51 | 0.69 | -1.04 |
| rank10 | chr07_m | hDOM | 31,812,707 | 1 | 0.98 | 0.08 | 0.13 | 1.0e-3 | 0.39 | 0.55 | 0.65 | -0.92 |
| rank11 | chr22_p | hDOM | 16,152,680 | 1 | 1.00 | 0.25 | 0.34 | 2.8e-2 | 0.43 | 0.36 | 0.74 | -0.40 |
| **rank** | **chromosome** | **method** | **aligned_bp** | **dir** | **scale** | **label** | **matched** | **FP** | **FN** | **F1** | **sizing** | **m_score** |
| m4 | chr05_m | mal | 54,916,593 | 1 | 1.13 | 24 | 19 | 5 | 13 | 0.68 | 37.29 | -4.43 |
| m5 | chr01_p | mal | 205,476,428 | 1 | 0.94 | 24 | 20 | 4 | 16 | 0.67 | 47.20 | -4.21 |
| m6 | chr03_m | mal | 119,629,443 | 1 | 1.08 | 24 | 19 | 5 | 14 | 0.67 | 36.18 | -3.97 |
| m7 | chr03_p | mal | 120,119,106 | 1 | 1.08 | 24 | 19 | 5 | 14 | 0.67 | 36.51 | -3.89 |
| m8 | chr07_m | mal | 31,812,707 | 1 | 1.00 | 24 | 22 | 2 | 20 | 0.67 | 73.53 | -3.65 |
| m9 | chr03_m | mal | 105,920,759 | -1 | 1.10 | 24 | 20 | 4 | 16 | 0.67 | 49.78 | -3.59 |
| m10 | chr09_p | mal | 110,295,803 | -1 | 0.95 | 24 | 19 | 5 | 19 | 0.61 | 24.80 | -3.11 |

**Figure S8. hDOM analysis report.** Representative web-based report showing a DNA molecule and its highest-ranked reference alignments identified by hDOM (rank1 and rank2) and Maligner (mal1 and mal2). Red and green signals represent the A/T-intensity backbone profile and nick-label positions, respectively. The matching-results tables list candidate chromosomal assignments and alignment metrics, including channel-specific correlations and hDOM scores for hDOM alignments, and label-matching statistics and Maligner scores for Maligner alignments. Additional candidate alignments can be selected for visual inspection using the “Select rank” control, and the green-channel display can be toggled using the “Green” button.

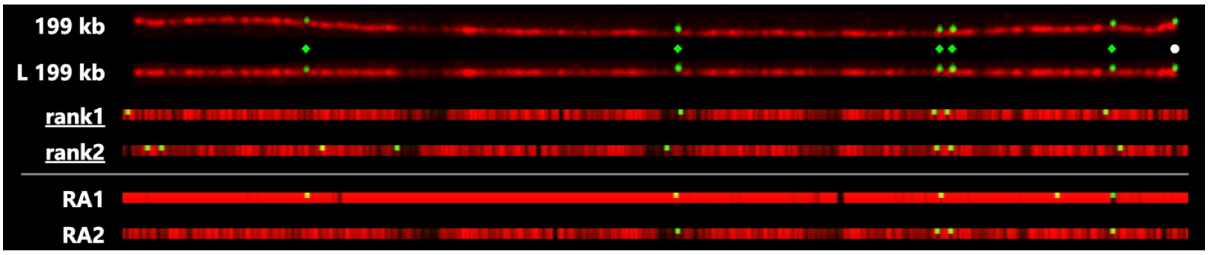


| rank | chr | method | aligned_bp | dir | scale | cc_r | cc_g | cc_rg2 | cc_rw | label | TP | FP | FN | F1_g | coh_w | h_score | acc_r |
|---|---|---|---|---|---|---|---|---|---|---|---|---|---|---|---|---|---|
| **rank1** | **chr04_m** | **hDOM** | **70,644,400** | **-1** | **1.05** | **0.49** | **0.68** | **2.3e-1** | **0.65** | **5** | **4** | **1** | **0** | **0.89** | **0.92** | **-57.58** | **0.631** |
| **rank2** | **chr04_p** | **hDOM** | **71,320,888** | **-1** | **0.98** | **0.51** | **0.47** | **1.1e-1** | **0.58** | **5** | **4** | **1** | **3** | **0.67** | **0.86** | **-19.20** | **0.564** |
| rank3 | chr07_p | hDOM | 37,885,325 | -1 | 0.98 | 0.01 | 0.27 | 0.0e+0 | 0.42 | 5 | 5 | 0 | 2 | 0.83 | 0.75 | -10.27 | 0.121 |

| rank | chr | method | ref start | ref end | dir | scale | −log10P | TP | FP | FN | aligned kb |
|---|---|---|---|---|---|---|---|---|---|---|---|
| **RA1** | **chr10_p** | **RefAligner** | **39,519,645** | **39,675,218** | **1** | **1.01** | **4.81** | **4** | **1** | **1** | **155.6** |
| RA2 | chr04_m | RefAligner | 70,658,990 | 70,743,613 | -1 | 1.02 | 4.27 | 4 | 0 | 0 | 84.6 |
| RA3 | chr04_p | RefAligner | 71,480,595 | 71,635,223 | -1 | 1.01 | 3.51 | 4 | 1 | 1 | 154.6 |

**Figure S9. Discordant placement of a DNA molecule by hDOM and RefAligner.** For this 199-kb molecule, hDOM ranked the maternal and paternal chromosome 4 homologs first and second (h_scores of −57.58 and −19.20, respectively). RefAligner’s top-ranked alignment (RA1), however, placed the molecule on chr10_p. This placement met the RefAligner confidence threshold of $-\log_{10}P \geq 4$ ($-\log_{10}P = 4.81$; TP = 4, FP = 1, FN = 1). The top-ranked hDOM placement on chr04_m corresponded to RefAligner’s second-ranked alignment (RA2), which also met the confidence threshold ($-\log_{10}P = 4.27$; TP = 4, FP = 0, FN = 0) but had an aligned length of only 84.6 kb, due to the $1^{st}$ label in the left. RefAligner’s third-ranked alignment (RA3) on chr04_p fell below the threshold ($-\log_{10}P = 3.51$). Although both placements met RefAligner’s confidence threshold, the molecule’s A/T profile matched the reference profile of chr04_m substantially better than that of chr10_p, providing stronger support for the top-ranked hDOM placement.

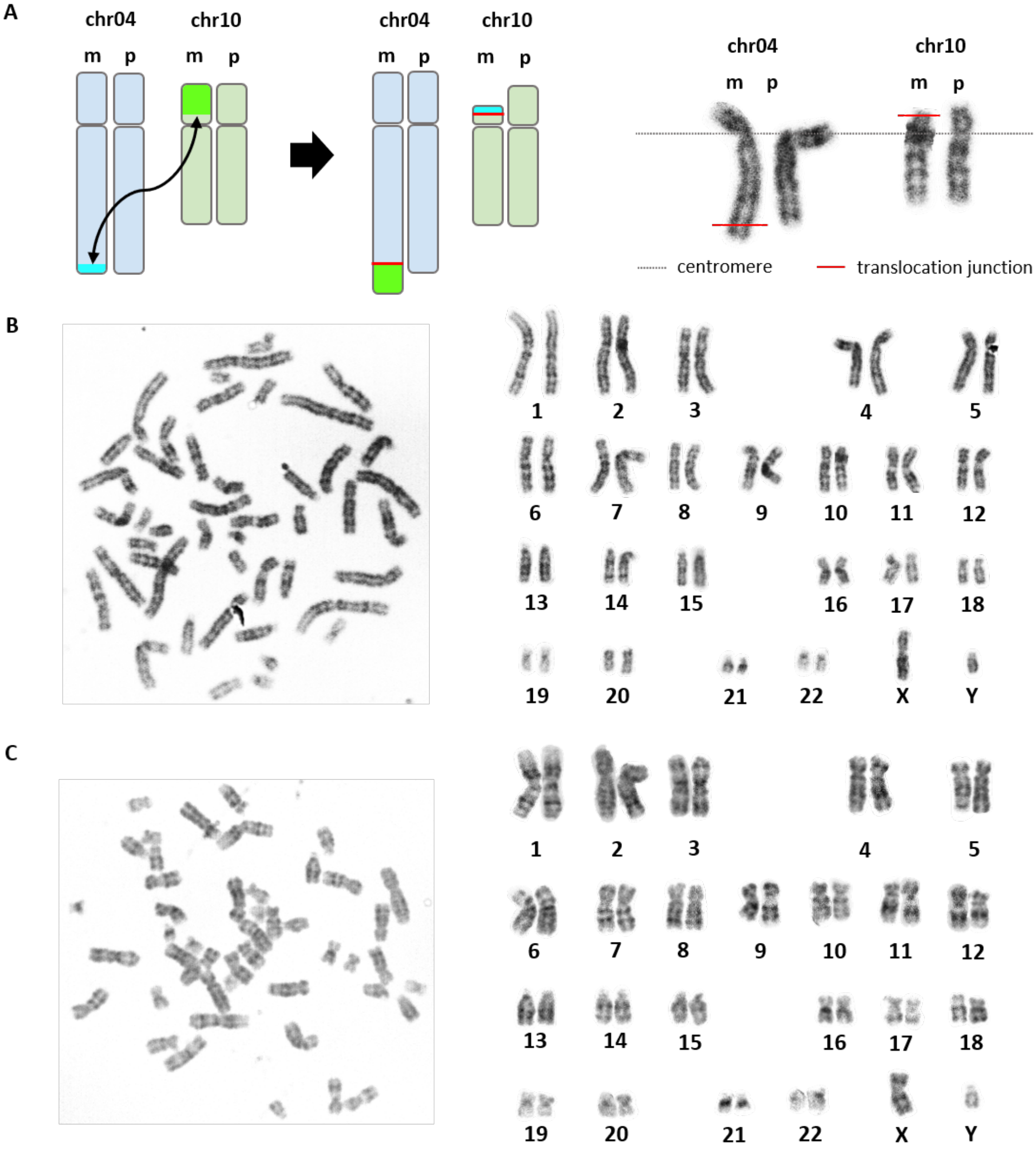


**Figure S10. Karyotype analysis of the t(4;10) translocation shown in Figure 5A.** (A) A schematic of the detected t(4;10) translocation (left) and the karyotyping result (right). The schematic depicts an exchange between the distal q arm of chromosome 4 and the distal p arm of chromosome 10. The chromosomes are aligned at the centromere position (black dotted line) and the translocation junctions are indicated by red lines. (B) A metaphase chromosome spread from a cell with the t(4;10) translocation (left) and the corresponding karyotype (right). (C) A metaphase chromosome spread from a cell without an observable translocation (left) and the corresponding karyotype (right)**.** The t(4;10) translocation was observed in 1 of the 12 cells.

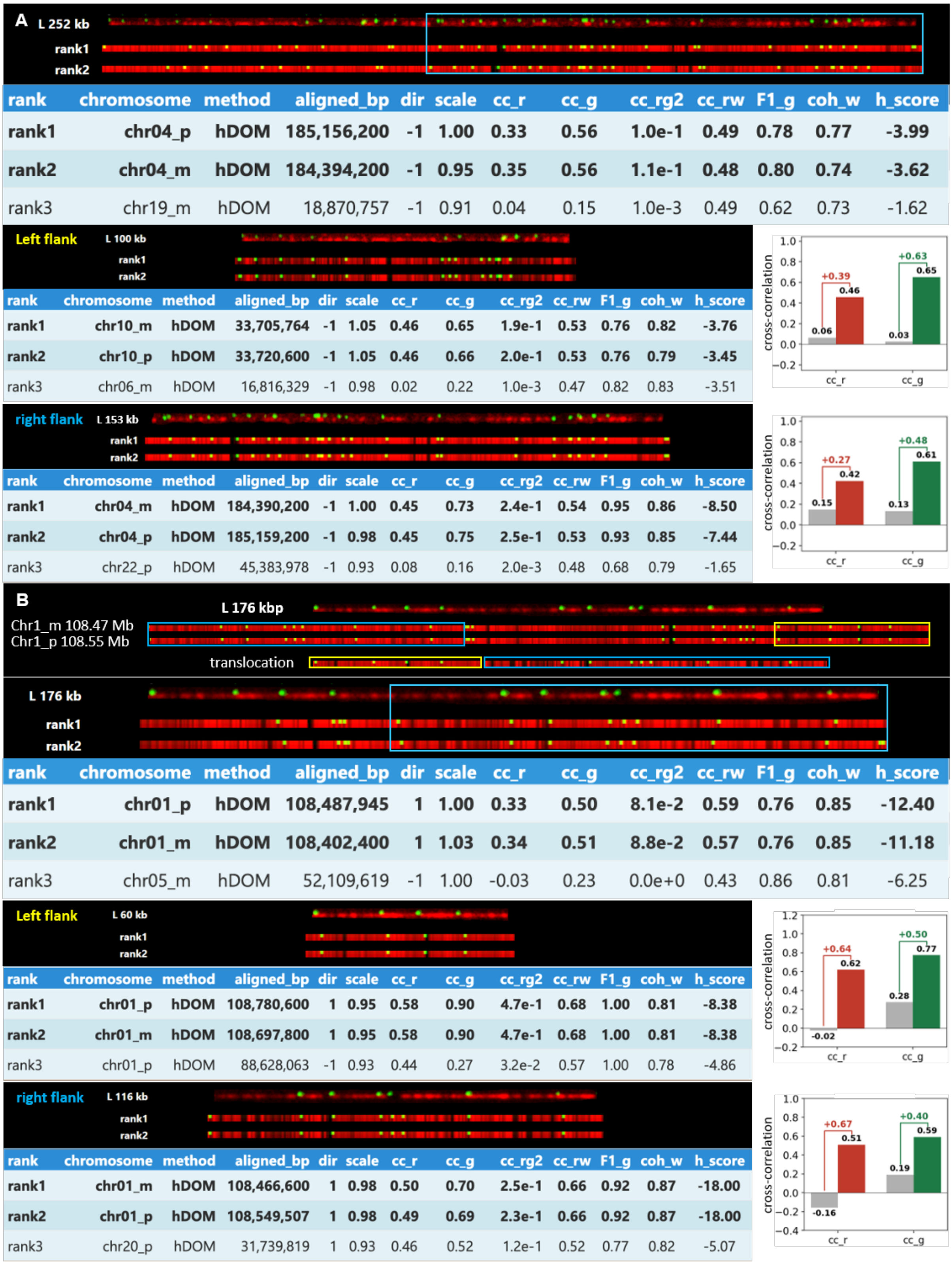


| rank | chromosome | method | aligned_bp | dir | scale | cc_r | cc_g | cc_rg2 | cc_rw | F1_g | coh_w | h_score |
|---|---|---|---|---|---|---|---|---|---|---|---|---|
| **rank1** | **chr04_p** | **hDOM** | **185,156,200** | **-1** | **1.00** | **0.33** | **0.56** | **1.0e-1** | **0.49** | **0.78** | **0.77** | **-3.99** |
| **rank2** | **chr04_m** | **hDOM** | **184,394,200** | **-1** | **0.95** | **0.35** | **0.56** | **1.1e-1** | **0.48** | **0.80** | **0.74** | **-3.62** |
| rank3 | chr19_m | hDOM | 18,870,757 | -1 | 0.91 | 0.04 | 0.15 | 1.0e-3 | 0.49 | 0.62 | 0.73 | -1.62 |

| rank | chromosome | method | aligned_bp | dir | scale | cc_r | cc_g | cc_rg2 | cc_rw | F1_g | coh_w | h_score |
|---|---|---|---|---|---|---|---|---|---|---|---|---|
| **rank1** | **chr10_m** | **hDOM** | **33,705,764** | **-1** | **1.05** | **0.46** | **0.65** | **1.9e-1** | **0.53** | **0.76** | **0.82** | **-3.76** |
| **rank2** | **chr10_p** | **hDOM** | **33,720,600** | **-1** | **1.05** | **0.46** | **0.66** | **2.0e-1** | **0.53** | **0.76** | **0.79** | **-3.45** |
| rank3 | chr06_m | hDOM | 16,816,329 | -1 | 0.98 | 0.02 | 0.22 | 1.0e-3 | 0.47 | 0.82 | 0.83 | -3.51 |

| rank | chromosome | method | aligned_bp | dir | scale | cc_r | cc_g | cc_rg2 | cc_rw | F1_g | coh_w | h_score |
|---|---|---|---|---|---|---|---|---|---|---|---|---|
| **rank1** | **chr04_m** | **hDOM** | **184,390,200** | **-1** | **1.00** | **0.45** | **0.73** | **2.4e-1** | **0.54** | **0.95** | **0.86** | **-8.50** |
| **rank2** | **chr04_p** | **hDOM** | **185,159,200** | **-1** | **0.98** | **0.45** | **0.75** | **2.5e-1** | **0.53** | **0.93** | **0.85** | **-7.44** |
| rank3 | chr22_p | hDOM | 45,383,978 | -1 | 0.93 | 0.08 | 0.16 | 2.0e-3 | 0.48 | 0.68 | 0.79 | -1.65 |

| rank | chromosome | method | aligned_bp | dir | scale | cc_r | cc_g | cc_rg2 | cc_rw | F1_g | coh_w | h_score |
|---|---|---|---|---|---|---|---|---|---|---|---|---|
| **rank1** | **chr01_p** | **hDOM** | **108,487,945** | **1** | **1.00** | **0.33** | **0.50** | **8.1e-2** | **0.59** | **0.76** | **0.85** | **-12.40** |
| **rank2** | **chr01_m** | **hDOM** | **108,402,400** | **1** | **1.03** | **0.34** | **0.51** | **8.8e-2** | **0.57** | **0.76** | **0.85** | **-11.18** |
| rank3 | chr05_m | hDOM | 52,109,619 | -1 | 1.00 | -0.03 | 0.23 | 0.0e+0 | 0.43 | 0.86 | 0.81 | -6.25 |

| rank | chromosome | method | aligned_bp | dir | scale | cc_r | cc_g | cc_rg2 | cc_rw | F1_g | coh_w | h_score |
|---|---|---|---|---|---|---|---|---|---|---|---|---|
| **rank1** | **chr01_p** | **hDOM** | **108,780,600** | **1** | **0.95** | **0.58** | **0.90** | **4.7e-1** | **0.68** | **1.00** | **0.81** | **-8.38** |
| **rank2** | **chr01_m** | **hDOM** | **108,697,800** | **1** | **0.95** | **0.58** | **0.90** | **4.7e-1** | **0.68** | **1.00** | **0.81** | **-8.38** |
| rank3 | chr01_p | hDOM | 88,628,063 | -1 | 0.93 | 0.44 | 0.27 | 3.2e-2 | 0.57 | 1.00 | 0.78 | -4.86 |

| rank | chromosome | method | aligned_bp | dir | scale | cc_r | cc_g | cc_rg2 | cc_rw | F1_g | coh_w | h_score |
|---|---|---|---|---|---|---|---|---|---|---|---|---|
| **rank1** | **chr01_m** | **hDOM** | **108,466,600** | **1** | **0.98** | **0.50** | **0.70** | **2.5e-1** | **0.66** | **0.92** | **0.87** | **-18.00** |
| **rank2** | **chr01_p** | **hDOM** | **108,549,507** | **1** | **0.98** | **0.49** | **0.69** | **2.3e-1** | **0.66** | **0.92** | **0.87** | **-18.00** |
| rank3 | chr20_p | hDOM | 31,739,819 | 1 | 0.93 | 0.46 | 0.52 | 1.2e-1 | 0.52 | 0.77 | 0.82 | -5.07 |

**Figure S11. Translocation Candidate Molecules.** Tables show hDOM-ranked alignments; bars and empirical p-values use fixed PCC placements and the refined junctions. (A) The 252-kbp molecule shown in Figure 5A maps initially to Chr4_p, homologous to the right flank locus. Separate flank assignments are Chr10_m (left) and Chr4_m (right); bars and p-values were computed at the PCC placements. Own-locus versus continuation gains in cc_r and cc_g are 0.39 and 0.63 (left), and 0.27 and 0.48 (right). Empirical p-values are 0.019 (A/T-profile channel) and 0.001 (nick-label channel). (B) A 176-kbp molecule maps initially to 108.49 Mb on Chr1_p, corresponding to the right flank’s locus. Separate flank assignments are 108.70 Mb on Chr1_m (left) and 108.47 Mb on Chr1_m (right), with similar scores for alternative parental haplotypes. Own-locus versus continuation gains in cc_r and cc_g are 0.64 and 0.50 (left), and 0.67 and 0.40 (right). Empirical p-values are 0.001 for both channels. This region contains highly similar segmental duplications encompassing NBPF paralogues, which can predispose the region to structural rearrangements [21,22].

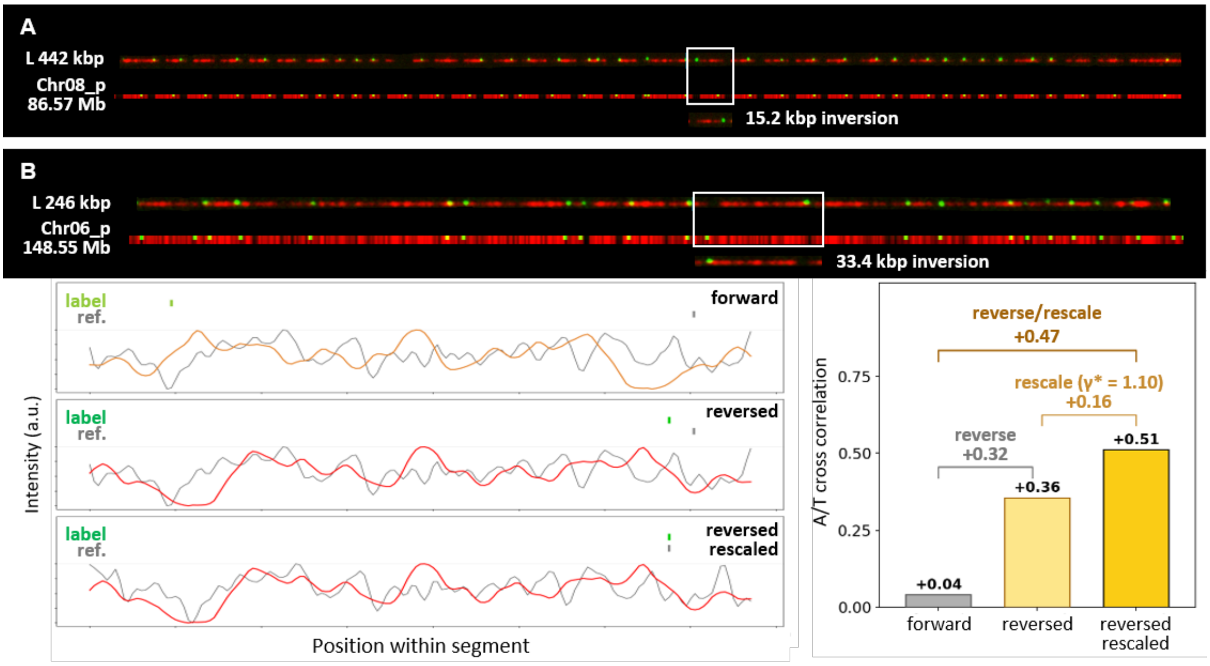


**Figure S12. Inversion Candidate Molecules**. (A) 442-kbp molecule mapped to Chr8_p at 86.57 Mb; inconclusive A/T-profile test due to high periodicity. A 15.2-kbp candidate inversion (white box), located within the REXO1L1 VNTR array, a structurally complex, inversion-prone region [23,24]. (B) A 246-kbp molecule mapped to Chr6_p at 148.55 Mb, with a 33.4-kbp reference-discordant segment (white box). Profiles and bars show the segment in the observed forward orientation, reversed in place, and reversed and rescaled ($\gamma^* = 1.10$), with cc_r of 0.040, 0.355 and 0.512 (empirical $p_T = 0.011$).
